# Distinct Mitochondrial Population Reprogramming Underlies MASLD Progression

**DOI:** 10.64898/2026.12.23.776399

**Authors:** Carmen Paredes-Yubero, Andrea Machmüller, Yun Kwon, Julia S. Brunner, Karsten Motzler, Surui Wang, Pamela Kakimoto, Daniel Haas, Qaaifah Gillani Syed, Revathi Sekar, Joël Tissink, Mark Haid, Fabien Riols, Timo D. Müller, Stephan Herzig, Lydia W. S. Finley, Anja Zeigerer, Natalie Krahmer

**Author notes:** Contributed equally (Carmen Paredes-Yubero, Andrea Machmüller, Anja Zeigerer, Natalie Krahmer). Corresponding author: Correspondence to Natalie Krahmer and Anja Zeigerer.

## Abstract

Metabolic dysfunction-associated steatotic liver disease (MASLD) represents a global health crisis, yet the cellular events driving its progression remain elusive. Here, we generated a spatiotemporal atlas of MASLD progression by deep learning-based organelle proteome profiling in a physiologically relevant mouse model, creating a comprehensive resource for uncovering disease drivers. Cross-species comparisons with human data revealed mitochondrial reprogramming and dysfunction as conserved and early features of disease evolution. We found that two mitochondrial subpopulations in hepatocytes, cytosolic mitochondria (CM), specialized for oxidative and catabolic metabolism, and peridroplet mitochondria (PDM), responsible for reductive anabolic processes, respond differently to disease progression. As liver fibrosis develops, PDMs adopt a reductive tricarboxylic acid cycle that directs glutamine into precursors for lipid production, while CMs retain canonical oxidative metabolism. These findings resolve a longstanding paradox of competing metabolic states within individual hepatocytes and highlight PDMs as a distinct organelle niche implicated in MASLD pathogenesis.

## Main

MASLD, currently estimated to affect 38% of the global population^1^, represents a growing public health challenge. Resmetirom, a thyroid hormone receptor-β agonist and the only approved therapeutic for MASLD, benefits only a subset of patients (∼30%)^2^, highlighting the urgent need for deeper mechanistic insight into disease progression. MASLD arises from a chronic imbalance between hepatic nutrient influx and metabolic capacity. Sustained nutrient excess overwhelms the liver’s ability to oxidize or export lipids, leading to pathological triglyceride accumulation and hepatic steatosis. While metabolic dysfunction-associated steatotic liver (MASL) remains benign in many individuals, 20-30% of cases progress to metabolic dysfunction-associated steatohepatitis (MASH)^3^, a progressive, inflammatory condition marked by complex alterations in liver tissue architecture, progressive fibrosis, organ failure, and ultimately requiring liver transplantation.

Profound changes in metabolism accompany MASLD progression. A hallmark of this transition is a shift toward enhanced *de* n*ovo* lipogenesis in hepatocytes, which contributes to the excessive dietary overload-driven accumulation of lipid droplets (LDs) and lipotoxicity. The resulting lipid burden disrupts organelle function and initiates cellular stress responses, including endoplasmic reticulum (ER) stress pathway activation^4^ and mitochondrial dysfunction^5^. Additionally, an impairment of Golgi apparatus structure and secretory pathway function leads to reduced lipoprotein secretion, further exacerbating lipid accumulation^6,7^. These perturbations compromise hepatocyte identity, induce apoptosis, and trigger the release of inflammatory and fibrogenic mediators, thereby perpetuating immune activation and fibrotic remodeling^8^.

Despite the clinical importance of MASLD, the molecular and subcellular mechanisms driving disease progression remain poorly understood. Although organelle-specific dysfunction plays a central role in many pathogenesis^9^, these changes have not been systematically or temporally mapped *in vivo* in MASLD progression. Here, we comprehensively examined the changes underlying the transition from MASL to MASH, focusing on cellular organelles to better understand molecular pathogenesis. A deeper understanding of how subcellular organization and metabolic processes are altered during MASLD progression may uncover fundamental principles of organelle failure in metabolic disease.

### The GAN Diet Mouse Model Recapitulates Human MASL to MASH Transition

A major challenge in MASLD research is the lack of preclinical models that replicate the full trajectory of human disease, encompassing metabolic dysfunction, steatosis, inflammation, and fibrosis. Commonly used models, such as high-fat or choline-deficient diets, reproduce only partial aspects, either failing to induce the complete histopathological spectrum or lacking relevant metabolic features. To overcome this limitation, we used the Gubra-Amylin-NASH (GAN) diet-based mouse model^10,11^. In this model, mice develop steatosis by 12 weeks and only a subset of them (two-thirds) fibrosis beginning around 20 weeks, similar to MASLD patients^11,12^. GAN-fed mice gained body weight, fat mass, and liver weight, while losing muscle mass, compared to age-matched control mice fed a chow diet (Extended Data Figure 1a-d). Serum parameters changed progressively, consistent with known alterations in MASLD^13^ (Supplementary Table 1). To ensure cohort homogeneity for resource-intensive multi-omics profiling, we pre-screened samples for serum alanine aminotransferase (ALT) and aspartate aminotransferase (AST) levels as readouts for liver injury (Figure 1a, b). We excluded poor responders based on AST/ALT ratios; the resulting homogeneous cohort exhibited hallmark features of advanced MASLD, including severe steatosis, inflammation, and fibrosis (Figure 1c-g and Extended Data Figure 1e-i).

**Figure 1.**
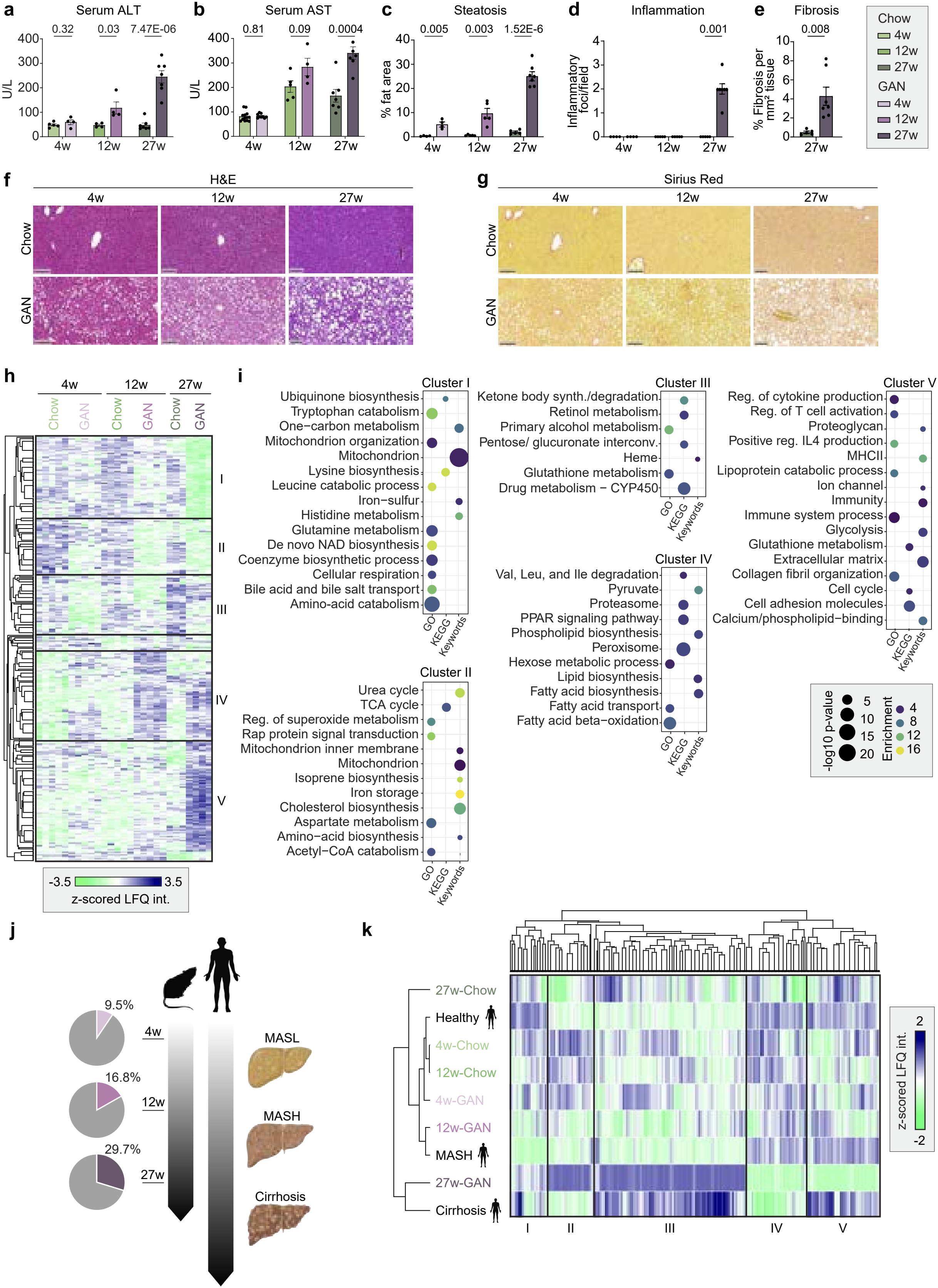
GAN diet mouse model recapitulates advanced MASLD and liver proteome changes in human patients. (a) Serum ALT and (b) AST levels (unpaired two-sided Student’s *t*-test per timepoint; for a: n=5 for 4w-chow, n=4 for 4w-GAN, 12w-chow, 12w-GAN, n=7 for 27w-chow, and 27w-GAN; for b: n=13 for 4w-chow, n=9 for 4w-GAN, n=5 for 12w-chow, n=4 for 12w-GAN, n=7 for 27w-chow and 27w-GAN). Quantification of (c) steatosis (unpaired two-sided Student’s *t*-test per timepoint; n=4 for 4w-chow and 4w-GAN, n=5 for 12w-chow, 12w-GAN, 27w-chow, n=7 for 27w-GAN), (d) inflammation (Mann-Whitney *U* test; n as in c), and (e) fibrosis (unpaired two-sided Student’s *t*-test per timepoint; n=5 for 27w-chow, n=7 for 27w-GAN). Quantifications based on (f) H&E and (g) Sirius Red staining of liver tissue sections. Scale bars, 100 µm. In bar plots, individual data points represent biological replicates. Bars represent means; error bars represent SEM. (h) Unsupervised hierarchical clustering of significantly regulated proteins (unpaired two-sided Student’s *t*-test per timepoint, FDR<0.05; n=5, except n=3 for 27w-chow and n=4 for 27w-GAN). (i) Representative enriched GO terms, KEGG pathways, and keywords for clusters in (h) (one-sided Fisher’s exact test, FDR<0.1). Bubble size reflects the p-value, and color reflects the enrichment score. A complete list of enrichments is provided in Source Data Figure 1. (j) Percentage of significantly regulated proteins at each timepoint (unpaired two-sided Student’s *t*-test per timepoint, FDR<0.05; n as in h) and comparison of temporal MASLD progression in the GAN diet-based mouse model with human disease states. (k) Unsupervised hierarchical clustering of mouse and human liver proteomes matched to disease stages (Liu et al.^14^; human: n=15 for control, 20 for MASH, 15 for cirrhosis).

To track molecular changes during MASLD progression, we profiled liver proteomes and transcriptomes in chow- and GAN-fed mice at 4, 12, and 27 weeks (Figure 1h, i, Extended Data Figure 2a-f, and Supplementary Table 2). Both datasets showed high reproducibility, clear stage separation, and progressively increased dysregulation over time (Figure 1j and Extended Data Figure 2a-f). Comparative analysis revealed low mRNA-protein correlations (<0.45) (Extended Data Figure 2g) and variable pathway-level responses (Extended Data Figure 2h), indicating widespread post-transcriptional regulation. Unsupervised clustering of differentially expressed proteins uncovered distinct temporal patterns (Figure 1h, i). Early stages were marked by downregulation of core metabolic pathways, many of them mitochondrial, including the urea cycle, amino acid metabolism, and drug metabolism (Clusters II and III). Conversely, lipid, peroxisomal, and pyruvate metabolism (Cluster IV) were upregulated early, coinciding with steatosis onset. In later stages, proteins involved in fibrotic and inflammatory pathways (Cluster V) were upregulated, aligning with histological fibrosis at this stage. In parallel, metabolic dysfunction worsened over time, with pronounced dysregulation of bile acid transport and mitochondrial pathways, including amino acid, one-carbon, NAD metabolism, and respiration (Cluster I). Notably, mitochondrial processes appeared enriched across nearly all clusters, with distinct functions disrupted at different stages, indicating a central role in disease progression.

To assess the translational relevance of the GAN model, we compared liver proteomes from GAN diet-fed mice with human liver samples spanning the MASLD spectrum^14^ (Figure 1j, k). Chow-fed and early-stage GAN mice (4 weeks) clustered closely with healthy human livers, whereas GAN mice at 12 weeks clustered with human MASH, and those at 27 weeks with cirrhosis. Cross-species pathway analysis revealed conserved upregulation of ECM remodeling, cytoskeletal reorganization, and inflammatory signaling (Extended Data Figure 2i, Cluster III). Disruptions in core liver functions, including sulfur metabolism, cholesterol and drug metabolism, bile acid transport, and mitochondrial pathways, were also conserved across species (Cluster IV). Although 27-week GAN mice retained some proteomic features more consistent with MASH than cirrhosis, such as preserved lipid metabolism in Cluster V, this likely reflects the more advanced disease stage in the human cirrhosis cohort. Nonetheless, the overall molecular trajectory in mice closely mirrored human MASLD progression, thus highlighting the translatability of our study to human disease. The cross-species conservation of mitochondrial dysregulation, evident from early stages and becoming more pronounced over time, suggests that mitochondrial reprogramming is a key and conserved feature of MASLD pathogenesis.

### A Spatiotemporal Proteome Atlas Uncovers Protein Relocalization in MASLD

In addition to protein abundance, subcellular localization is a key determinant of protein function and may be altered in disease. While protein mislocalization has been implicated in various pathological contexts, such as cancer^15^ and neurodegeneration^16^, these insights have primarily come from studies of individual proteins. Its role in metabolic liver diseases such as MASLD, particularly at a systemic level, remains poorly characterized. Conventional bulk transcriptomic or proteomic analyses do not capture this spatial layer of information. To investigate the contribution of spatial cellular reorganization to MASLD pathogenesis in a systematic manner, we generated a temporally resolved, organelle proteomic atlas of the liver tissue from mice fed the GAN diet at 4, 12, and 27 weeks (Supplementary Table 3), timepoints that correspond to early, intermediate, and advanced stages of the human disease. As controls, we used age-matched chow-fed mice (six biological replicates per group). Systematic maps of protein localization were generated using protein correlation profiling (PCP). This quantitative organelle proteomics method infers protein localization based on co-sedimentation with organelle markers across density gradient fractions, enabling global localization mapping^17,18^ (Figure 2a). For each timepoint, 24 fractions were analyzed per biological replicate and condition using liquid chromatography–mass spectrometry (LC-MS), quantifying between 1,790 and 6,408 proteins per fraction. This resulted in organellar maps encompassing 6,538 to 8,180 proteins for each biological replicate (Extended Data Figure 3a). These maps predominantly reflect the biology of hepatocytes, the major cell type in the liver (>80% of tissue mass^19^), although contributions from less abundant or infiltrating cell types, particularly at later timepoints, cannot be entirely excluded.

**Figure 2.**
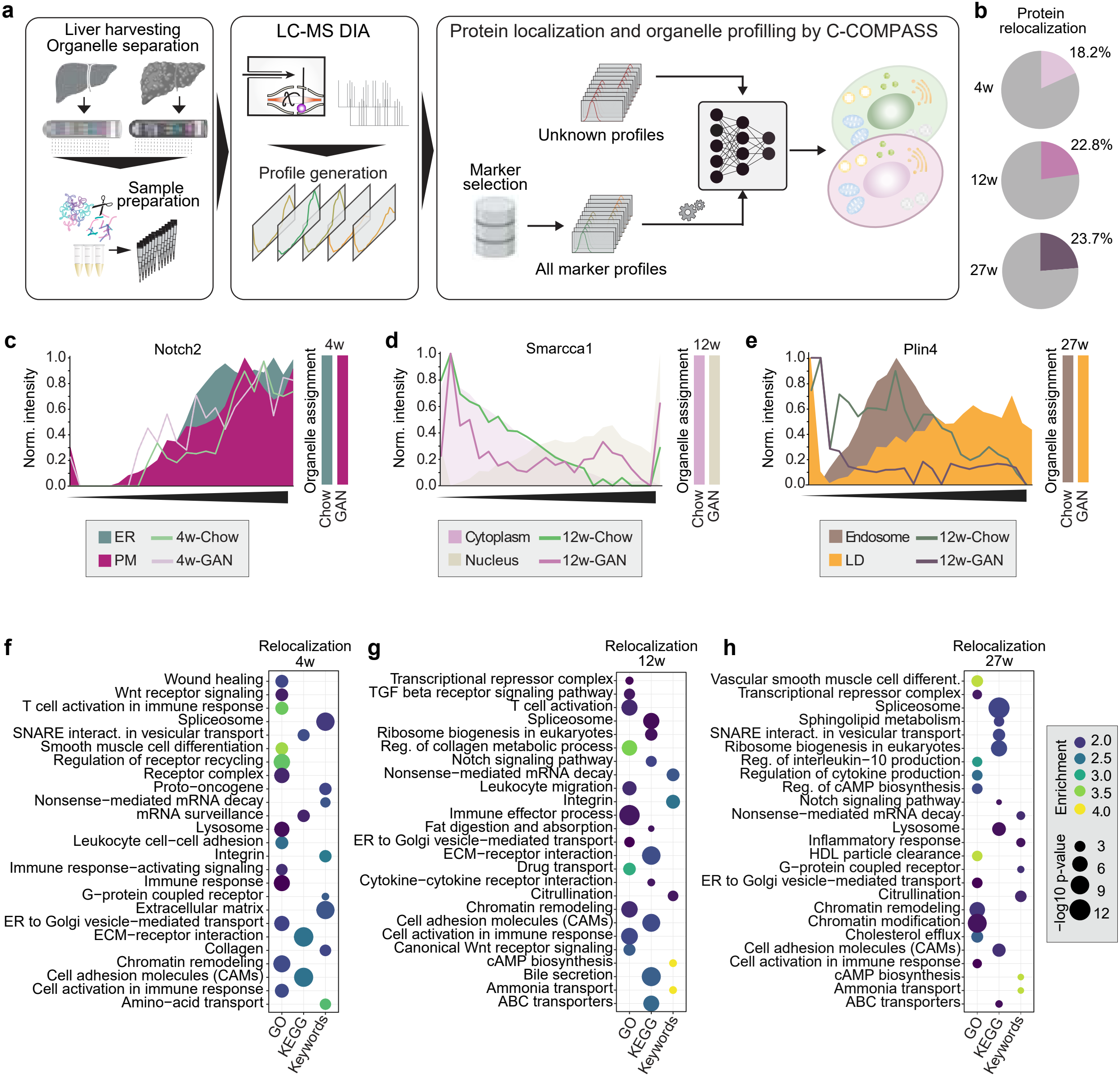
A temporally resolved organelle proteomic atlas of MASLD progression. (a) Schematic representation of the study design. Liver proteomic and transcriptomic analyses were performed to match human and mouse disease states. Cellular maps of distinct disease states were generated by protein correlation profiling, and protein localization was determined using the neural-network-based C-COMPASS software^20^ trained with experimentally validated organelle markers. (b) Percentage of relocalized proteins from detected proteins at all three timepoints (RLS>1; n=6 per condition). (c)-(e) Median PCP profiles of indicated positive control proteins relocalized at each timepoint overlaid with organelle marker profiles (filled profiles). Bars indicate organelle assignments; (n=6). (f)-(h) Plots of representative GO terms, KEGG pathways, and Keywords enriched among relocalized at each timepoint (one-sided Fisher’s exact test, FDR<0.1). Bubble size reflects the p-value, and color reflects the enrichment score. A complete list of enrichments is provided in Source Data Figure 2.

Using unsupervised hierarchical clustering combined with Gene Ontology Cellular Component (GO CC) term enrichment analysis, we identified 12 distinct subcellular compartments with enrichment for a cellular component, including all major membrane-bound organelles and two membrane-less categories (Extended Data Figure 3b, c). Protein localization was inferred using C-COMPASS, a neural network-based regression framework we recently developed^20^ (Nat. Methods in press), trained on a curated marker set derived from the HeLa cell proteomic map^21^ and the Human Protein Atlas^22^ for the identified compartments. High prediction accuracies were achieved for mitochondria, lysosomes, and peroxisomes (up to 90%). At the same time, nuclear and plasma membrane proteins showed lower accuracy, likely due to overlapping fractionation profiles and the dynamic, multi-localization of these proteins (Extended Data Figure 3d). Overall, C-COMPASS achieved a weighted average localization accuracy of approximately 74% across all conditions (Extended Data Figure 3e). The number of compartment assignments remained stable across timepoints and conditions, indicating the robustness of the spatial proteomic maps (Extended Data Figure 3f).

To quantify subcellular reorganization, we computed a Relocalization Score (RLS). RLS is the sum of absolute differences in compartment association scores between conditions and ranges from 0 (no change) to 2 (complete redistribution). The proportion of proteins with an RLS>1, indicating that half of the protein pool relocalizes, increased with disease progression, affecting 18.2% of proteins at 4 weeks, 22.8% at 12 weeks, and 23.7% at 27 weeks of GAN diet feeding (Figure 2b and Extended Data Figure 3g-i). To validate our approach, we first examined localization profiles and organelle assignments for established MASLD regulators involved in inflammatory signaling, fibrosis, and lipid metabolism. In our dataset, Notch2, a key component of the Notch signaling pathway implicated in hepatic inflammation and fibrosis^23^, relocalized from the plasma membrane to the ER at 4 weeks, consistent with ligand-induced activation (Figure 2c). By 12 weeks, Smarcc1, a chromatin remodeling factor within the SWI/SNF complex and downstream effector of inflammatory TGF-β signaling and involved in fibrosis^24^, translocated from the cytoplasm to the nucleus (Figure 2d). At 27 weeks, Plin4, an LD-associated protein regulated by PPAR signaling, was recruited to LDs (Figure 2e), consistent with its function in LD expansion^25^.

Systematic enrichment analysis of relocalized proteins revealed widespread disruption of key cellular processes, including vesicular trafficking, chromatin organization, transcription, membrane transport, and major signaling pathways. Remarkably, by just 4 weeks of GAN diet treatment, pathways linked to fibrosis and inflammation, such as Wnt, Notch, integrin, and GPCR signaling, as well as T cell activation and ECM remodeling, were already enriched, indicating an early pathway activation (Figure 2f). These spatial shifts persisted through later disease stages (Figure 2g, h), suggesting that for some processes, strong relocalization patterns precede molecular-level changes and imply that the trajectory toward disease progression may be set before changes in protein abundance. Indeed, we observed no increase in inflammatory and pro-fibrotic factors on the transcriptome level at the early disease stage (Extended Data Figure 1e-i). Activation of fibrosis and inflammation was only detectable on the proteome and histology level at 27 weeks (Figure 1h, i), indicating that protein relocalization might act as an early indicator of disease progression.

Additionally, spatial proteomics adds an orthogonal layer of information to conventional expression profiling, enabling the identification of additional candidates for disease players and functional follow-up. For example, pathway enrichment analysis revealed the enrichment of GPCRs across all timepoints, a receptor class of high interest for pharmacotherapies. We identified seven GPCRs (e.g., Gpcr5c, Gpr39, and Gpr82), with altered localization during disease progression (Extended Data Figure 4a), an indicator of potential changes in signaling activity, several of which are genetically associated with hepatic traits in the Type 2 Diabetes Knowledge Portal (T2DKP)^26^ (Extended Data Figure 4b). Notably, Gprc5c, an orphan GPCR with hepatocyte-enriched expression^22^, relocated during disease without corresponding changes in abundance, and was strongly linked to serum ALT levels. This exemplifies how spatial proteomics can reveal context-specific changes in signaling and prioritize therapeutic candidates overlooked by expression-based analyses alone.

### Organelle Profiling Reveals Mitochondrial Reprogramming in MASLD

To extend our analysis from individual protein relocalization to broader organelle–level changes during disease progression, we systematically investigated subcellular remodeling in MASLD. We aimed to uncover organelle–specific contributions and identify molecular signatures of compartmental dysfunction. To this end, we integrated quantitative liver proteomics with subcellular localization data from PCP. Using an organelle–centric approach, we analyzed proteins confidently assigned to specific compartments and showing significant abundance changes at one or more disease timepoints. Temporal clustering of these proteins enabled dynamic modeling of compartment–specific proteomes and revealed extensive organelle–level remodeling across disease progression (see Methods).

We focused on organelles previously linked to MASLD pathogenesis. LDs, whose expansion is a hallmark of the disease^27^, showed a 2.4-fold increase in BODIPY staining (Extended Data Figure 5a, b) and a 20% increase in LD-associated proteins (Extended Data Figure 5c). This was accompanied by upregulation of proteins involved in lipid and retinol metabolism (Clusters IV and V), reduced levels of autophagy proteins essential for LD turnover²³ (Cluster II), and suppression of cholesterol biosynthetic enzymes (Cluster I), consistent with feedback from dietary cholesterol excess (Extended Data Figure 5d, e). We next examined the ER, a central node in lipid metabolism and stress responses. UPR activation and the upregulation of ER stress markers were confirmed on the transcriptional level (Extended Data Figure 5f), alongside an approx. 10% increase in ER protein content (Extended Data Figure 5g). Proteomics revealed enhanced ER–Golgi transport (Cluster V), reflecting an associated secretory pathway expansion. The response was dominated by lipid-metabolic adaptations, upregulation of enzymes involved in lipid and unsaturated fatty acid synthesis (Cluster VI), and downregulation of linoleic acid, arachidonic acid, retinol, and cholesterol metabolism (Clusters II and III). By 27 weeks, increased inflammatory signaling and glycoprotein processing (Cluster VII) marked fibrotic progression (Extended Data Figure 5h, i).

Since our integration of liver proteomics data from humans and mice indicated that mitochondrial changes and dysfunction are not merely a late consequence but appear as an early and conserved driver of disease progression, we next turned our attention to mitochondria. Mitochondrial proteins and functions were consistently enriched across dysregulated clusters (Figure 1j, k, and Extended Data Figure 2i), in agreement with previous studies implicating mitochondrial dysfunction in the disease pathogenesis^28,29^. Reduction in mitochondrial Tom20 staining by approx. 30% occurred already at early stages and persisted over time (Extended Data Figure 6a, b), which coincided with an early 20% decrease in total mitochondrial protein abundance (Extended Data Figure 6c). Temporal clustering of proteins assigned to mitochondria via C-COMPASS revealed alterations detectable at 4 weeks, marked initially by the downregulation of proteins involved in mitochondrial translation (Figure 3a, b; Cluster II). As the disease progressed, this suppression extended to a broader set of mitochondrial functions. Downregulation of Cluster III, evident at 4 weeks and more pronounced by 12 weeks, included components of the electron transport chain (ETC), ATP synthase, amino acid metabolism, and the urea cycle, consistent with progressive mitochondrial dysfunction. In contrast, proteins involved in fatty acid β-oxidation, lipid transport, and ketogenesis (Cluster I) were upregulated at 27 weeks, likely reflecting compensatory adaptations to chronic lipid overload.

**Figure 3.**
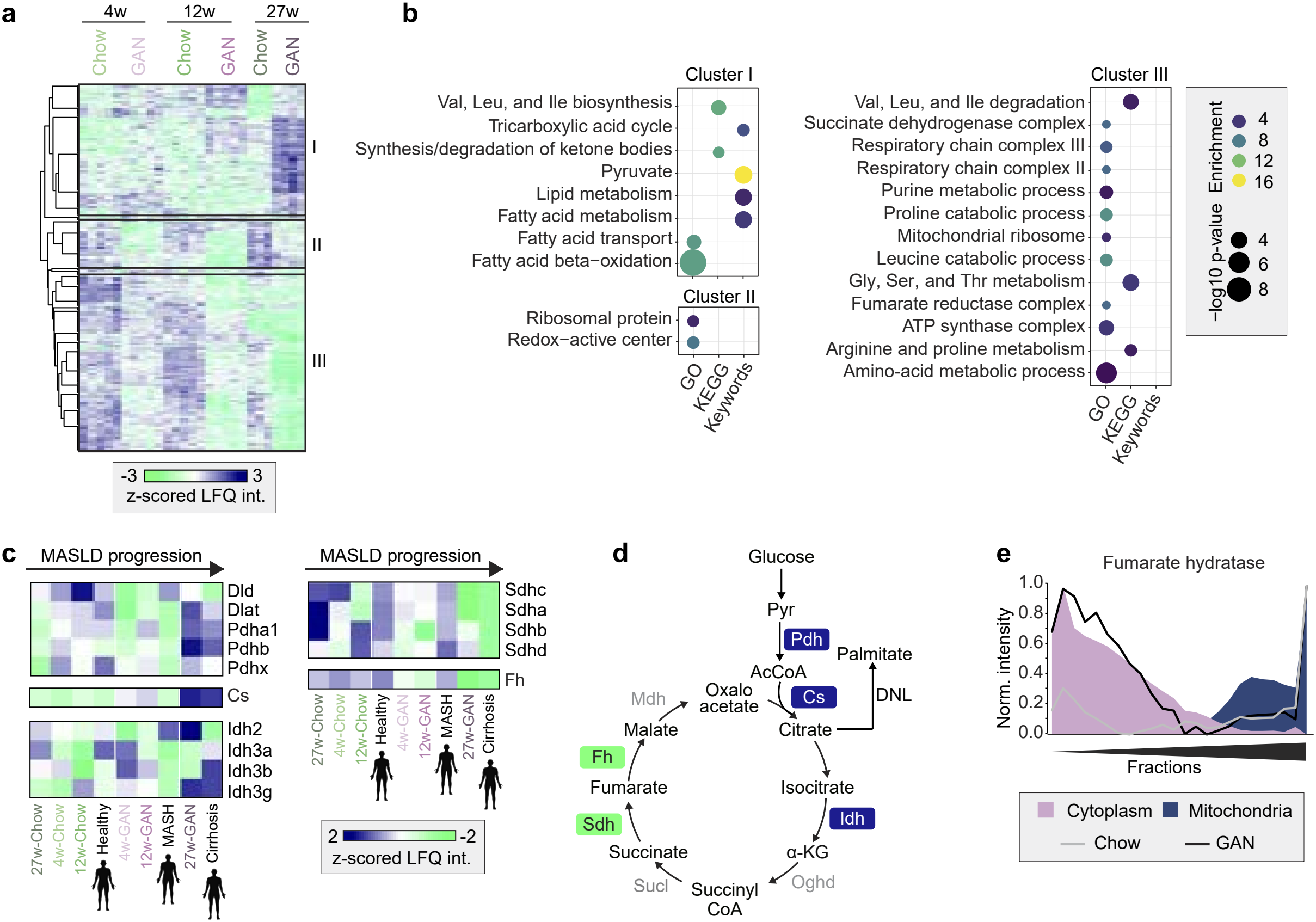
Organelle profiling reveals reprogramming of mitochondrial pathways. (a) Unsupervised hierarchical clustering of protein levels of proteins with mitochondrial localization in at least one condition (RLS>1; n=6) and a significant change in liver proteome (unpaired two-sided Student’s t-test, FDR<0.05; n=5, except n=3 for 27w-chow and n=4 for 27w-GAN). (b) Plots of representative enriched GO terms, KEGG pathways, and keywords (one-sided Fisher’s exact test, FDR<0.15) relocalized at each timepoint. Bubble size reflects the p-value, and color reflects the enrichment score. A complete list of enrichments is provided in Source Data Figure 3. (c) Heatmaps of protein levels of TCA cycle enzymes with conserved changes in MASLD progression. Human and mouse protein intensities were individually z-scored (mouse: n=5, except n=3 for 27w chow and n=4 for 27w GAN; human: n=15 for control; n=20 for MASH; n=15 for cirrhosis). (d) Scheme of the TCA cycle, consistently downregulated proteins indicated in green and upregulated proteins in purple. (e) Median PCP profiles of fumarate hydratase at 27 weeks of GAN diet or chow diet overlaid with marker profiles of cytoplasm and mitochondria (filled profiles; n=6).

Interestingly, while most metabolic pathways showed coordinated regulation, TCA cycle enzymes were split across multiple clusters (Figure 3a, b). While the TCA cycle GO term was enriched in upregulated Cluster I, key enzymes, such as succinate dehydrogenase (Sdh) and fumarate hydratase (Fh), segregated into the downregulated Cluster III. Comparative analysis of mouse and human proteomics^14^ (Figure 3c) revealed a conserved, progressive pattern: Fh and Sdh were downregulated, whereas pyruvate dehydrogenase (Pdh), citrate synthase (Cs), and at least one isocitrate dehydrogenase (Idh) isoform were upregulated in both datasets (Figure 3d). Our PCP data further indicated altered subcellular distribution of Fh, with increasing relocalization to the cytosol and corresponding depletion from mitochondria (Figure 3e). This regulation pattern suggests a disruption of the canonical TCA cycle, characterized by the upregulation of proximal components and a break of the cycle at distal steps, particularly during the advanced stages of disease progression. Importantly, this pattern of mitochondrial dysfunction and metabolic TCA cycle reprogramming was absent in livers from mice fed a conventional high-fat diet (HFD), which induces steatosis without MASLD progression (Extended Data Figure 6d, e). In this prior study from our labs, HFD-induced steatosis did not indicate a loss of mitochondrial functions or reprogrammed TCA cycle activity^6^, suggesting that mitochondrial reprogramming is a distinguishing early feature of progressive, non-benign MASLD.

### Advanced MASLD Coincides with a Break of the Canonical TCA Cycle

Cells can adopt distinct modes of TCA cycle activity that influence key decisions regarding their fate, including proliferation, differentiation, and survival. The classical model, known as the canonical or oxidative TCA cycle, involves the complete mitochondrial oxidation of acetyl-CoA through a series of enzymatic steps (Figure 3d). However, during stem cell differentiation, an alternative, non-canonical TCA cycle has been described, wherein mitochondrial citrate is exported to the cytosol to fuel *de* n*ovo* lipogenesis, with oxaloacetate regenerated to sustain cycle continuity^30^. In addition, TCA cycle metabolic reprogramming can occur, particularly in cancers, where glutamine enters the TCA cycle at the level of α-ketoglutarate and, instead of undergoing oxidation, is redirected through reductive carboxylation to produce citrate, thereby supporting anabolic metabolism^31,32^. Given the observed bifurcation of the TCA cycle in GAN-fed mice, we hypothesized that this dysregulation observed in MASLD reflects a comparable reprogramming aimed at promoting citrate and subsequent lipid accumulation, the hallmark of MASLD^33^.

To determine whether mitochondrial proteomic remodeling was coupled to functional changes in central carbon metabolism, we performed stable isotope tracing with [U–¹³C]glucose and [U–¹³C]glutamine in primary hepatocytes from chow– or GAN diet–fed mice at 12 and 27 weeks (Figure 4a, b). After *ex vivo* incubation with labeled substrates, incorporation of isotopes into TCA intermediates was quantified. At 12 weeks, only modest differences in glucose and glutamine usage in the TCA cycle were detected, with glutamine predominantly fueling the TCA cycle (Extended Data Figure 7a). By 27 weeks, pronounced shifts in substrate usage were evident (Figure 4c). This transition coincided with proteomic changes: at 12 weeks, only partial downregulation of select TCA enzymes was seen, whereas by 27 weeks, enzymes segregated clearly into up– and downregulated clusters (Figure 3c). At 27 weeks, hepatocytes from chow-fed mice maintained glutamine as the primary contributor to the TCA cycle labeling. In contrast, hepatocytes from GAN-fed mice incorporated more external glucose-derived carbon, reduced external glutamine contribution, and enhanced glutamine synthesis from glucose (Figure 4c, d). These findings indicate a shift in the external carbon source from predominant glutamine usage to an equal usage of glucose and glutamine to fuel the TCA cycle during MASLD progression.

**Figure 4.**
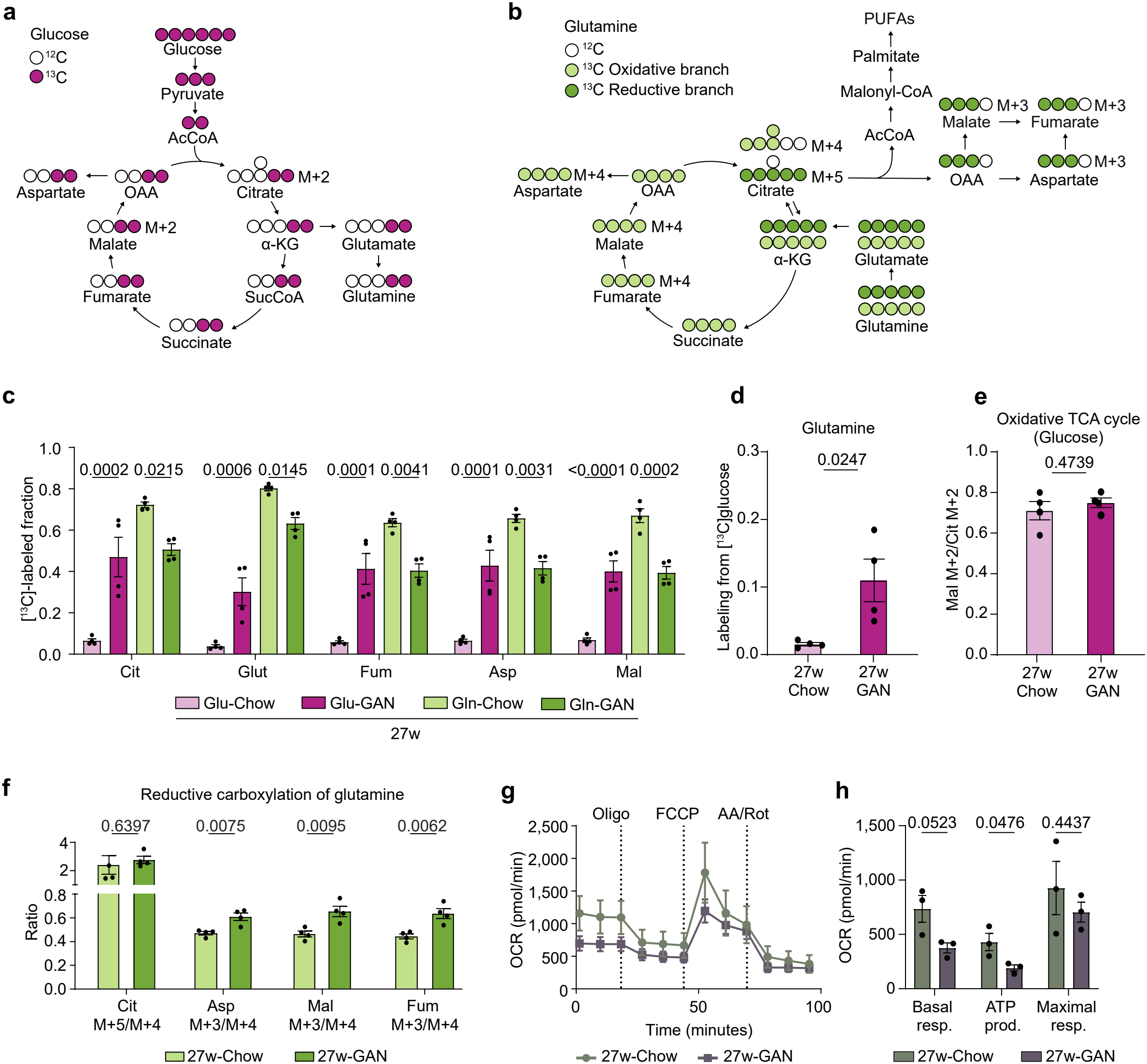
Reprogramming of the TCA cycle in MASLD. (a, b) Schematics of label incorporation for [¹³C]glucose and [¹³C]glutamine tracing. (c) Fractional labelling of TCA cycle intermediates from [¹³C]glucose and [¹³C]glutamine in hepatocytes isolated from chow- and GAN-fed mice at 27 weeks (two-way ANOVA with Bonferroni’s multiple comparisons test; n=4). (d) Levels of [¹³C]glucose-derived glutamine and (e) ratio of m+2 malate to m+2 citrate from [¹³C]glucose in hepatocytes from chow- and GAN-fed mice after 27 weeks on diet (unpaired two-sided Student’s *t*-test; n=4). (f) Ratios of the reductive to oxidative carboxylation of glutamine markers from [¹³C]glutamine under the indicated conditions (unpaired two-sided Student’s *t*-test for each comparison; n=4). (g) Oxygen consumption rate (OCR) in primary hepatocytes from chow- or GAN-fed mice at 27 weeks, with quantification of (h) basal respiration, ATP production, and maximal respiration (unpaired two-sided Student’s *t*-test; n=3). Individual data points represent biological replicates. Bars represent means; error bars represent SEM.

Metabolic tracing further revealed a paradoxical labeling pattern. In glucose-labeled hepatocytes, the ratio of malate m+2 to citrate m+2 (mal+2/cit+2) remained unchanged (Figure 4a, e). Since m+2 citrate is generated from uniformly labeled glucose and subsequently converted to m+2 malate through the oxidative TCA cycle, the lack of changes in the mal+2/mit+2 ratio suggests that GAN hepatocytes retain a canonical oxidative TCA cycle for glucose metabolism in MASLD. In contrast, glutamine tracing revealed a disease-dependent shift toward reductive carboxylation. While oxidative glutamine metabolism yields m+4-labeled citrate, aspartate, malate, and fumarate, reductive metabolism produces citrate m+5 and m+3 isotopologues in malate, fumarate, and aspartate (Figure 4b). In MASLD, we observed an increased ratio of reductive to oxidative intermediates derived from glutamine (Figure 4f), indicating reductive carboxylation to potentially fuel citrate production that can be used for *de* n*ovo* lipogenesis. This metabolic reprogramming was only evident at 27 weeks, but not at 12 weeks (Extended Data Figure 7b, c), correlating with reduced cellular respiration and ATP production in OCR assays (Figure 4g, h, and Extended Data Figure 7d-g). Indeed, total levels of citrate increased at 27 weeks, suggesting an increase in its synthesis rate (Extended Data Figure 7h). These findings link mitochondrial dysfunction in advanced MASLD to TCA remodeling for reductive glutamine utilization, and citrate production for *de novo* lipogenesis.

However, this duality, where oxidative glucose metabolism is preserved alongside increased reductive glutamine metabolism, presents a seemingly paradoxical situation. Although metabolic tracing reveals distinct substrate fates, TCA cycle enzymes act on shared intermediates and cannot distinguish between the sources of incoming carbon. This raises a fundamental question: how can these opposing flux modes, oxidative and reductive, coexist?

### Metabolic Specialization of Peridroplet vs. Cytosolic Mitochondria

We hypothesized that opposing modes of the TCA cycle activity cannot be sustained within a single mitochondrial compartment and instead require spatial segregation. In lipid–storing organs, LD accumulation drives the formation of two spatially and functionally distinct mitochondrial subpopulations: LD–tethered peridroplet mitochondria (PDMs) and cytosolic mitochondria (CMs)^34–37^. To investigate their specialization and contribution to TCA cycle reprogramming in MASLD, we isolated PDMs and CMs from livers of chow– or GAN–fed mice at 27 weeks (when the TCA cycle reprogramming is fully established), using differential centrifugation^37^, followed by mass spectrometry–based lipidomic and proteomic profiling (Figure 5a).

**Figure 5.**
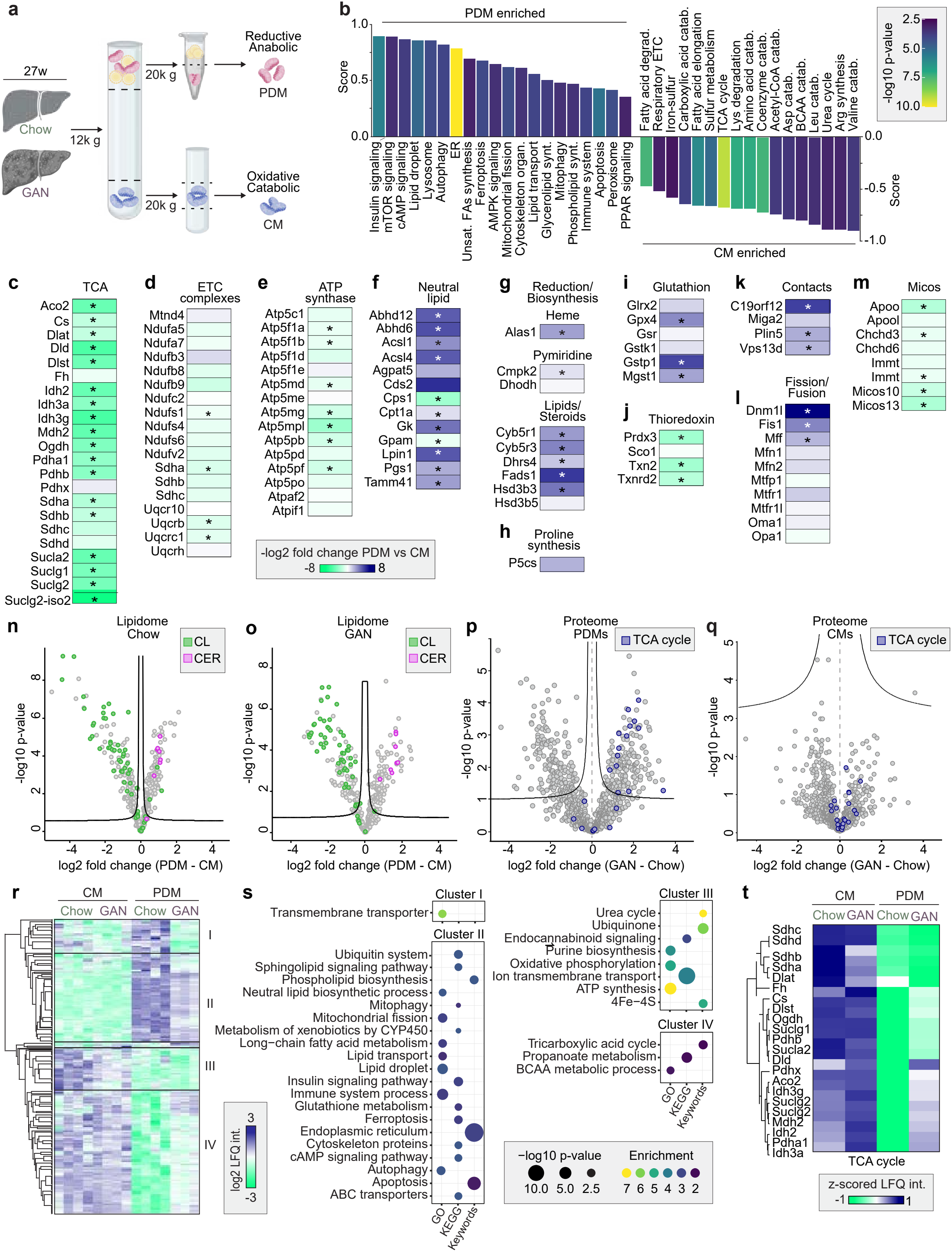
Characterization of mitochondrial subpopulations in MASLD. (a) A schematic of CM and PDM purification from the livers of mice on the 27-week GAN or chow diet, for proteomic and lipidomic analyses. (b) Two-sided 1D annotation enrichment comparing PDM and CM proteomes (chow and GAN combined; FDR<0.15; n=8 CMs, n=7 PDMs). Plots show enrichment scores for selected GO terms, KEGG pathways, and keywords; positive scores indicate enrichment in PDMs, negative in CMs. Color reflects the p-value. A complete list of enrichments is provided in Source Data Figure 5. (c-m) Log₂ fold changes (PDM vs CM) for proteins in the indicated pathways at 27 weeks (* indicates unpaired two-sided Student’s *t*-test, FDR<0.05; n=4, except GAN n=3). Values are from chow livers; P5cs is only shown for the GAN group since it was not detected in the chow group. (n, o) Volcano plots show changes in lipid species concentrations in PDMs vs CMs in mice on (n) the chow or (o) GAN diet. The green color indicates cardiolipins (CL) and the pink indicates ceramides (CER). The black line indicates the significance threshold (unpaired Student’s *t*-test, FDR<0.05; n=4). (p, q) Volcano plots show changes in the proteomes of (p) PDMs and (q) CMs in mice on the GAN versus the chow diet at 27 weeks. The black line indicates the significance threshold (unpaired Student’s *t*-test, FDR<0.05; n=4, except PDM GAN=3). (r) Proteomes of PDMs and CMs in chow- and GAN-fed mice. Mitochondrial proteins were selected, median-normalized, filtered for significant changes (one-way ANOVA, FDR<0.05; n=4, PDM GAN n=3), and z-scored LFQ intensities were clustered hierarchically. The heatmap highlights distinct CM and PDM profiles and diet-dependent remodeling. (s) Plots of representative enriched GO terms, KEGG pathways, and Keywords (one-sided Fisher’s exact test, FDR<0.15) in the indicated clusters. Bubble size reflects the p-value, and color reflects the enrichment score. A complete list of enrichments is provided in Source Data Figure 5. (t) Z-scored median levels of TCA cycle enzymes in PDMs and CMs determined via proteomics (n=4, except for PDM GAN n=3).

Principal component analysis revealed mitochondrial subtype (PC1) and disease state (PC2) as the primary axes of variation at both proteome and lipidome levels (Extended Data Figure 8a, b). Functional 1D-annotation enrichment comparing proteomes from PDMs and CMs, normalized to total mitochondrial protein levels to enable comparison of specialization at the level of individual mitochondria, revealed distinct mitochondrial composition and function (Figure 5b). CMs were enriched for the urea cycle, ETC activity, ATP synthesis, and oxidative pathways such as β–oxidation and amino acid catabolism. In contrast, PDMs were enriched for mitophagy, nutrient sensing and signaling pathways, and reductive biosynthesis such as lipid and phospholipid synthesis. This segregation mirrors recent reports describing spatial separation of oxidative and reductive processes in mitochondrial subpopulations in cell culture under nutrient challenges^38^.

Analysis of fold–change ratios for proteins involved in catabolic/oxidative versus anabolic/reductive pathways further confirmed this specialization. CMs were enriched for all enzymes of the TCA cycle, ETC, and subunits of the ATP synthase complex (Figure 5c-e), consistent with oxidative metabolism. In contrast, PDMs were enriched for enzymes mediating neutral lipid and phospholipid biosynthesis and for enzymes responsible for other reductive anabolic reactions, including Alas1/2 (heme synthesis), Cmpk2 and Dhodh (pyrimidine biosynthesis), and P5cs (proline synthesis), previously identified as a marker of reductive mitochondria^38^ (Figure 5f, h). Redox metabolism also diverged: PDMs showed an upregulation of enzymes involved in glutathione metabolism (Figure 5i), a broad–spectrum redox system^39^, whereas CMs preferentially expressed thioredoxin system components (Figure 5j), which is particularly important for maintaining redox homeostasis within the ETC^40^. PDMs further showed increased levels of LD-mitochondria contact site proteins (Figure 5k) and regulators of mitochondrial fusion and fission, consistent with reports that mitochondrial dynamics contribute to the spatial segregation of these subpopulations^38^ (Figure 5l). In CMs, components of the Micos complex were increased (Figure 5m), indicating enhanced cristae formation required for efficient ETC activity.

Lipidomic profiling further supported this functional specialization, revealing distinct lipid compositions in CMs and PDMs (Figure 5n, o). Specifically, the profile of cardiolipins, a mitochondria-specific lipid class, essential for regulating membrane curvature and organizing the ETC^41^ was distinct (Extended Data Figure 8c). Cardiolipin molecular species in CMs from chow-fed mice exhibited limited structural diversity, with only seven major species. These species predominantly comprised 70 or 72 carbon atoms, constituting over 50 mol% of the total cardiolipin pool. Cardiolipin 72:8, likely a tetraoleoyl cardiolipin, previously described as essential for ETC function^42^, emerged as the predominant species in CMs (Extended Data Figure 8c), which corresponds to the higher ETC activity as indicated by our previous proteomic analysis. In contrast, PDMs had less cardiolipin, which was characterized by a higher abundance of species with 74:12 and 76:12 carbon atoms. Together, these findings support previous reports of distinct mitochondrial subpopulations upon LD formation and provide detailed insights into this specialization.

### Distinct Mitochondrial Reprogramming and TCA cycle modes in MALSD

As MASLD progressed, mitochondrial subpopulations exhibited distinct remodeling patterns, with PDMs emerging as the most profoundly affected compartment (Figure 5p-s). CMs underwent only mild remodeling at the proteome level in the livers of GAN-fed mice, characterized primarily by decreased levels of proteins involved in the urea cycle and oxidative phosphorylation (Figure 5r, s, Cluster III), consistent with changes observed in the total liver proteome (Figure 1h, i). By contrast, PDMs displayed extensive downregulation of proteins essential for their reductive functions, including enzymes involved in heme, neutral lipid, phospholipid, and sterol biosynthesis, as well as components of mitochondrial fission and glutathione metabolism (Figure 5r, s, Clusters II and III, and Extended Data Figure 9a-d). In addition, transmembrane transporters such as Vdacs and the branched-chain amino acid transporter Slc25a44, the coenzyme A transporter Slc25a35, and the dicarboxylate transporter Slc25a16 were downregulated (Figure 5r, s, Cluster I), suggesting a reduced metabolite influx into PDMs at advanced stages of MASLD.

At the lipidomic level, the GAN diet induced remodeling in both organelle populations at 27 weeks (Extended Data Figure 9e, f). In particular, the cardiolipin profiles underwent substantial remodeling, including a depletion of cardiolipin 72:8 in CMs (Extended Data Figure 9g, h, and Extended Data Figure 8c), previously reported to be associated with reduced ETC capacity^43–45^, and a reduction of the PDM-specific species 74:12 and 76:12 (Extended Data Figure 9g, Extended Data Figure 8c). PDMs were further particularly affected by an accumulation of ceramides, bioactive sphingolipids that destabilize mitochondrial membranes, impair respiration, and activate stress signaling pathways^46^ (Extended Data Figure 9i). These lipid alterations likely contributed to the observed membrane instability and disrupted nutrient signaling in PDMs.

The metabolic reprogramming of PDMs was accompanied by pronounced changes in TCA cycle enzymes at 27 weeks (Figure 5p-t). Under healthy conditions, PDMs displayed low levels of TCA cycle enzymes, consistent with their role in reductive metabolism. In the livers of GAN–fed mice, however, PDMs upregulated proximal TCA cycle enzymes, including Cs, Aco2, Idh isoforms, and Pdha1, and slightly reduced Fh and the Sdh complex levels (Figure 5t), mirroring the expression pattern observed in the total liver proteome (Figure 3c). This non–uniform pattern of the TCA enzyme expression likely created a break in the canonical cycle and enhanced reductive carboxylation of glutamine (as supported by our metabolic tracing studies). These changes were specific to PDMs, as TCA cycle enzyme levels in CMs remained essentially unchanged (Figure 5p, t), indicating that CMs maintained a canonical oxidative TCA cycle while PDMs shifted toward reductive carboxylation. This shift resulted in a spatial compartmentalization of metabolism at LD-associated sites, where PDMs reprogrammed their TCA cycle to increase citrate production. This reprogramming fueled enzymes involved in *de novo* lipogenesis, which were enriched in PDMs^34^ (Extended Data Figure 9j). Lipidomic analysis further supported this by revealing increased accumulation of free fatty acids and storage lipids, triglycerides, diacylglycerols, and cholesteryl esters, in PDMs from 27-week GAN-fed mice compared to both chow controls and CMs under all conditions (Extended Data Figure 9k). Altogether, our proteomic and lipidomic analyses suggest a substantial metabolic reprogramming of the PDM subpopulation in MASLD, and particularly, a loss of their reductive function during disease progression.

## Discussion

Understanding how organelle dysfunction contributes to impaired liver function and drives metabolic disease is crucial for identifying therapeutic targets in MASLD. Here, we provide a temporally resolved subcellular proteomic atlas from a mouse model that closely mirrors human disease progression. By integrating spatial proteomics with transcriptomics, we reveal that alterations in protein localization and organelle architecture often precede changes in gene expression and protein abundance, implicating spatial reorganization as an early and potentially causal event in disease pathogenesis. Importantly, we identify mitochondrial dysfunction not as a late consequence of hepatocellular failure, but as an early and conserved driver of MASLD progression. This spatial-temporal framework offers a different perspective for understanding how organelle remodeling shapes disease trajectories.

Metabolic organs constantly adapt to fluctuating dietary states and environmental conditions, encountering diverse nutrient inputs over time. The liver, for instance, simultaneously oxidizes substrates for ATP production and stores excess nutrients as lipids within intracellular LDs^47^. These opposing reactions both depend on mitochondrial functions and must be coordinated within the same organelle. Our data support the concept that, even under physiological conditions, hepatic mitochondria segregate into two spatially and functionally distinct subpopulations: CMs and PDMs. In concordance with a previous study^34^, we find that CMs, which likely predominate in chow–fed livers, sustain canonical oxidative functions, including ETC activity and the TCA cycle. We further show that they are enriched in long–chain cardiolipins and ATP synthase complexes, consistent with well-developed cristae structure and high oxidative capacity. By contrast, PDMs, present in low numbers under healthy conditions, exhibit reduced levels of ETC components and ATP synthase, shorter–chain cardiolipins, and increased expression of proteins involved in reductive biosynthesis, phospholipid metabolism, and triglyceride synthesis. Among these proteins is P5cs, a key enzyme in proline biosynthesis and a recognized marker of reductive mitochondrial populations^38^. This dichotomy mirrors mitochondrial subpopulations described in nutrient–starved cultured cells, where oxidative and biosynthetic functions segregate. It also aligns with emerging evidence that LD–associated mitochondria in various tissues display distinct functional profiles, suggesting a conserved mechanism of mitochondrial specialization^37,38,48–50^. How these functionally distinct organelles are maintained across tissues and how they change in disease or metabolic states remain critical open questions.

Our data further demonstrate that mitochondrial dysfunction in MASLD reflects not only a global reduction in mitochondrial abundance or a decrease in mitochondrial proteins but also a dynamic remodeling of mitochondrial subpopulations. With the onset of MASLD, LDs start to accumulate, which is accompanied by an increase in PDMs, consistent with an upregulation of proteins involved in fatty acid, lipid, and phospholipid biosynthesis. As MASLD progresses, CMs undergo modest remodeling, including reduced expression of urea cycle enzymes, ATP synthase, and ETC components. However, combined with the effect of an overall ∼20% reduction in mitochondrial content, this results in a significant decrease in canonical oxidative functions. These changes are reflected in the total liver proteome and emerge as an early and conserved feature of the disease in both mice and humans, in concordance with previous reports^5,51^. Notably, PDMs are not inherently pathological; under physiological conditions, reductive mitochondria likely fulfill specialized biosynthetic roles. Indeed, enzymes for *de* n*ovo* lipogenesis and triglyceride synthesis are shown to localize to LDs to facilitate LD formation^37,52,53^. However, with dramatic LD expansion in MASLD, PDMs undergo an extensive remodeling and loss of critical functions, including components of glutathione metabolism and other reductive biosynthetic pathways. Together with the reduced expression of mitochondrial fission factors and the depletion of cardiolipins, these findings point to a profound alteration in the functional identity of PDMs in the late–stage disease. Intriguingly, we observe a specific upregulation of P5cs alongside filament formation, features that appear to actively drive mitochondrial specialization and the emergence of a reductive population^38^. Given that P5cs is linked to proline synthesis^54^, which is further associated with the induction of fibrosis^55^, the occurrence of these changes at the onset of fibrosis raises the possibility that PDM–mediated proline production contributes to fibrogenesis. Whether this represents a fibrosis–promoting step warrants further investigation.

This spatial and functional dichotomy also provides a mechanistic explanation for our metabolic tracing data, which reveal coexisting, substrate–specific oxidative and reductive TCA cycle activities in late–stage MASLD. While CMs retain oxidative glucose metabolism and glutamine synthesis, PDMs upregulate proximal TCA cycle enzymes to mediate reductive carboxylation of glutamine–derived α–ketoglutarate, generating citrate for *de* n*ovo* lipogenesis at the LD surface^52,53^ (Figure 6). This would lead to the expansion of accumulated lipids in the liver during the disease progression. However, we also observe a reduction in levels of enzymes involved in diacylglyceride synthesis in PDMs, such as glycerol kinase, Agpat5, Gpam, and Lpin1. While at this stage, the total capacity might be preserved by an increase in PDMs, this could lead to a continued disease progression towards a potential reduction in the liver’s capacity to store free fatty acids and produce LDs. In addition, Slc25a35, the primary transporter of coenzyme A required for fatty acid expansion^56^, is reduced in PDMs of 27-week GAN livers, further supporting this hypothesis. The triggers underlying this TCA cycle shift remain to be determined, but the transition to the reductive TCA cycle coincides with a worsening urea cycle dysfunction. Supporting this connection, studies in Arg2–knockout models show that urea cycle impairment leads to defective mitochondrial oxidative metabolism and increased reliance on glutamine anaplerosis, metabolic features that parallel those observed in PDMs and exacerbate lipid deposition^46^.

**Figure 6.**
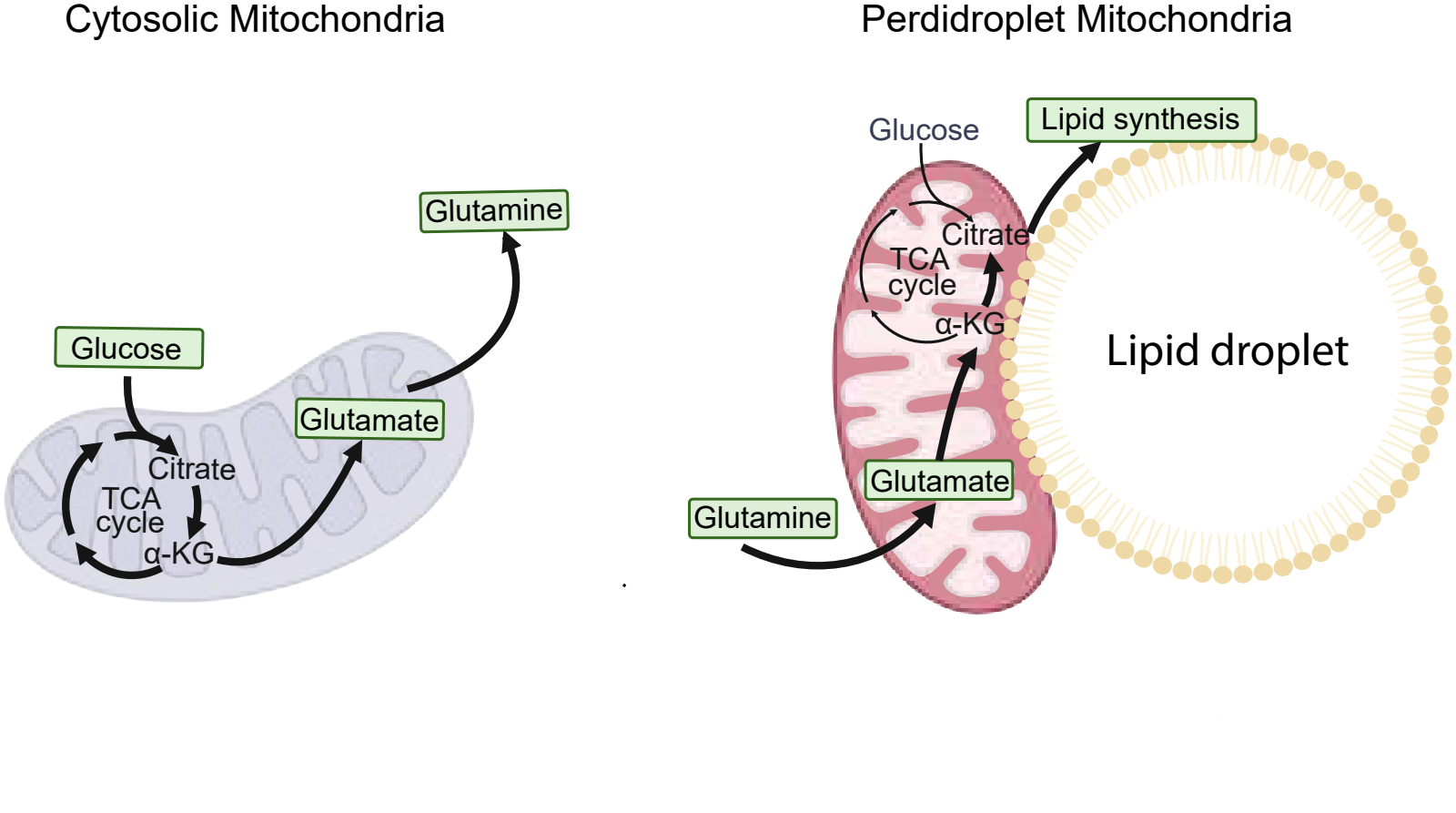
Proposed model of TCA cycle substrate flux in mitochondrial populations in MASLD progression. CMs specialize in oxidative and catabolic reactions. In MASLD, they maintain a canonical oxidative TCA cycle by using glucose as the primary substrate and producing glutamine. PDMs, specialized for catabolic and reductive metabolism, switch with disease progression to increased reductive carboxylation using glutamine as substrate and provide citrate close to the LD surface, where *de novo* lipogenesis enzymes and the triglyceride synthesis machinery are located.

In summary, by leveraging our subcellular atlas, we redefine mitochondrial dysfunction not merely as a loss of their overall oxidative capacity but as a targeted metabolic reprogramming within specific subsets of mitochondria. These changes drive a vicious cycle of impaired ETC activity and ATP synthesis, coupled with enhanced citrate production, which can fuel lipid production. This metabolic reprogramming defines cellular fate and shapes the progression of disease. Our model identifies mitochondrial subpopulation dynamics as a critical regulatory axis and a promising target for therapeutic intervention before the onset of irreversible liver damage.

## Materials and Methods

### Mouse Model

All procedures were approved by the government of Upper Bavaria (ROB-55.2-2532.Vet_02-17-49, ROB-55.2-2532.Vet_02-21-66, ROB-55.2-2532.Vet_02-22-64) and carried out following institutional guidelines and the recommendations of the institutional animal welfare officer. Mice were housed in a controlled environment with specific pathogen-free conditions, following a 12-h dark-light cycle at 22°C in the animal facility of the Helmholtz Center, Munich, Germany. Mouse studies were conducted using male C57BL/6N mice purchased from Charles River Laboratories. Mice had *ad libitum* access to GAN (Research Diets, D09100310i) or regular chow (Altromin, 1314) for 4, 12, or 27 weeks, starting at 8 weeks of age. Mice were randomly assigned to groups based on initial body weight.

At the end of the experiment, mice were fasted for 6 h and sacrificed by cervical dislocation and decapitation. Blood serum was collected, and tissues were dissected, snap-frozen in liquid nitrogen, and stored at -70 to -80°C until further analysis.

### Blood Analysis

To assess serum levels of albumin, ALT, AST, ALP, total protein, LDH, total bile acids, urea, cholesterol, LDL, HDL, and triglycerides, chow- and GAN-fed mice were euthanized, blood was collected, and serum isolated by centrifugation at 10,000 × g for 10 minutes. Biochemical parameters were quantified using the Beckman Coulter AU480 Chemistry Analyzer.

To assess plasma AST and ALT in chow- or GAN-fed mice, blood was collected at 25 weeks via tail-vein puncture into heparinized collection tubes. Plasma was isolated by centrifugation at 2,000 × g for 5 minutes at 4°C. Enzymatic activities were quantified using commercially available assay kits (Sigma-Aldrich), according to the manufacturer’s protocols.

### Immunohistochemistry

Liver tissues were harvested, fixed in 4% (w/v) neutral buffered formalin, embedded in paraffin, sectioned into 3-µm consecutive slices, and stained with hematoxylin and eosin (H&E) and Sirius Red. Immunohistochemistry was carried out under standardized conditions using the Discovery XT automated staining system (Ventana Medical Systems). All staining and analyses were performed by the Pathology and Tissue Analytics Core Facility at Helmholtz Munich.

### Automated Image Analysis

Quantitative image analysis of liver sections was performed using Definiens Developer XD 2 software (Definiens AG), following previously established protocols^57,58^. Lipid accumulation was quantified morphometrically on H&E-stained sections by calculating the percentage of tissue area occupied by lipid vacuoles relative to the total liver tissue area. Fibrosis was assessed by determining the proportion of Sirius Red-stained area as a percentage of the total analyzed tissue area.

Inflammatory foci were quantified manually at a 20× magnification. For each sample, five to 10 systematically selected fields were evaluated. An inflammatory focus was defined as a cluster of more than 4 mononuclear cells located in close proximity within the liver parenchyma, as observed in H&E-stained sections.

### Hepatocyte Isolation

Primary hepatocytes were isolated from mice fed a chow or GAN diet for 12 or 27 weeks via collagenase perfusion, as previously described^59^. Following intraperitoneal anesthesia with ketamine/xylazine, the liver was perfused through the vena cava with an EGTA-containing buffer for 5–10 minutes, followed by perfusion with a collagenase solution for 10–15 minutes. Upon visible tissue digestion, the liver was removed and placed in a small dish, where hepatocytes were gently released into suspension buffer before being filtered through a 100 nm mesh. Cells were subsequently washed twice by centrifugation at 50 × g for 5 minutes at 4°C and resuspended in fresh suspension buffer.

Following isolation, hepatocytes were seeded using William’s Medium E supplemented with 10% fetal calf serum (FCS), 5% penicillin-streptomycin, and 100 nM dexamethasone, and incubated at 37°C in a humidified atmosphere with 5% CO₂. Cells from chow-fed mice were allowed to adhere for 1 h, whereas those from GAN-fed mice were incubated for 2 h to promote sufficient attachment. Subsequently, all wells were gently washed once with PBS and incubated for another 3 h in William’s Medium E supplemented with 10% FCS, 5% penicillin-streptomycin, and 100 nM dexamethasone to support further cell adhesion. The medium was then replaced with William’s Medium E containing 10% FCS and 5% penicillin-streptomycin, omitting dexamethasone until the following day, when the experiment was conducted.

### Isotope Tracing

Primary mouse hepatocytes were seeded at a density of 1 million cells per well in collagen-coated 6-well plates to form a monolayer. The following day, cells were washed with PBS and cultured in experimental medium consisting of DMEM (glucose- and glutamine-free), 10% dialyzed FBS, and 5% penicillin-streptomycin. The medium was further supplemented with [^12^C]glucose and [^12^C]glutamine or the labeled versions of each metabolite: [U-^13^C]glucose or [U-^13^C]glutamine (Cambridge Isotope Laboratories) to a final concentration of 11 mM (glucose) and 2 mM (glutamine) for 6 h before collection. At collection, the medium was removed, and metabolites were extracted using 1 mL of ice-cold 80% methanol. After overnight incubation at −80°C, the lysates were centrifuged at 21,000 × g for 20 minutes to remove proteins. The cleared samples were further spiked with deuterated 2-hydroxyglutarate (d-2-hydroxyglutaric-2,3,3,4,4-d5 acid (d5-2HG), final concentration of 333 nM), which was used as an internal standard.

### GC-MS Analysis

Metabolite extracts were dried in an evaporator (Genevac EZ-2 Elite) and resuspended in 50 µL of 40 mg/mL methoxyamine hydrochloride in pyridine with shaking at 30°C for 2 h. Metabolites were further derivatized by adding 80 µL of N-methyl-N-(trimethylsilyl) trifluoroacetamide (Thermo Fisher Scientific) and 70 µL of ethyl acetate (Sigma-Aldrich) and then incubated at 37°C for 30 minutes. Samples were analyzed using an Agilent 7890A gas chromatograph coupled to an Agilent 5975C mass selective detector. The gas chromatograph was operated in splitless injection mode with constant helium gas flow at 1 mL/minute; 1 µL of derivatized metabolites was injected onto an HP-5ms column, and the gas chromatograph oven temperature increased from 60°C to 290°C over 25 minutes. Peaks representing compounds of interest were extracted and integrated using MassHunter v.B.08 (Agilent Technologies) and then normalized to both the internal standard (d5-2HG) peak area and the protein content of triplicate samples measured using the BCA assay (Thermo Fisher Scientific). All peaks were manually inspected and verified relative to known spectra for each metabolite. Steady-state citrate pool levels were derived by quantifying the following ions: d5-2HG, 354 m/z, and citrate, 465 m/z. Enrichment of [13C] was assessed by quantifying the abundance of the following ions: aspartate, 334-346 m/z; citrate, 465-482 m/z; glutamate, 363-368 m/z; fumarate, 245-254 m/z; and malate, 335-347 m/z. Correction for natural isotope abundance was performed using IsoCor (v.2.0).86^60^ .

### Seahorse

Mitochondrial respiration was evaluated using the Seahorse XFe24 Analyzer. Primary hepatocytes were seeded at a density of 30,000 cells per well in collagen-coated 24-well Seahorse microplates to form a monolayer. Hepatocytes were freshly isolated from mice fed a chow or GAN diet for 12 or 27 weeks and were plated immediately after isolation. After overnight incubation to allow attachment, the oxygen consumption rate (OCR) was measured. The mitochondrial stress test was performed by sequential injection of 2 μM oligomycin (to inhibit ATP synthase), 1 μM FCCP (to uncouple oxidative phosphorylation), and a mixture of 1 μM antimycin A and 1 μM rotenone (to block complexes III and I), respectively. Following the assay, OCR values were normalized to cell number using Hoechst 33342 staining (1 μM).

### Sample Preparation for Microscopy

To perform immunofluorescence on liver sections, mice were anesthetized by intraperitoneal injection of ketamine/xylazine and perfused with paraformaldehyde (PFA) and. Abdominal and thoracic cavities were opened to expose the liver and heart. Immediately afterwards, a needle was inserted into the right ventricle to initiate perfusion. The liver was first flushed with phosphate-buffered saline (PBS) for 5 minutes. Next, it was perfused with 4% PFA in PBS for 7–10 minutes, until the liver visibly hardened, indicating successful fixation. The liver was then removed, cut into smaller lobes, and kept overnight in 4% PFA. The following day, tissues were transferred into 30% sucrose in PBS for 3 days before being embedded in the optimal cutting temperature compound (OCT).

Cryosections of 6 μm thickness were prepared using a cryostat and mounted onto Superfrost Plus-treated microscope slides. Immunostaining was carried out by treating sections with 0.1% glycine in PBS for 5 minutes, followed by permeabilization with 0.1% Triton X-100 in PBS for 10 minutes. Sections were then blocked for 15 minutes with 3% bovine serum albumin (BSA) in PBS before primary antibody (anti-TOM20, Abcam ab78547) incubation in 3% BSA/PBS for 2 h at room temperature. After three 5-minute washes with 0.1% Triton X-100 in PBS, secondary antibodies were added in 3% BSA/PBS for 45 minutes at room temperature. Sections were washed again three times for 5 minutes each, and cell nuclei were stained with DAPI (Invitrogen D3571) (1:10,000) and LDs with Bodipy (Thermo Fisher D3922) (1:1,000) for 5 minutes. Sections were mounted with 0.1 g/mL MOWIOL 4-88 mounting medium and coverslips for imaging.

### Confocal Imaging

Immunostained samples were imaged using a laser-scanning confocal microscope (Olympus FluoView 1200; Olympus Corporation) equipped with UPlanSAPO oil immersion objectives (60×/1.35 NA and 40×/1.25 NA). Z-stack images were captured with a 600-nm step size. Fluorescence intensity was quantified using Fiji (ImageJ v1.54b)^61^ for individual images after background subtraction, considering a minimum of 30 cells, and using maximum intensity projections of the z-stacks. Representative images were selected from a minimum of three images per animal across three animals per condition, with at least 50 cells analyzed per group.

### Organelle Fractionation

PCP was performed as previously described^18^. Mice were perfused with ice-cold PBS, and half of the liver was mechanically disrupted on ice using a tissue homogenizer in a lysis buffer composed of a 1:1 ratio of tissue to a buffer containing 20% sucrose, 20 mM Tris (pH 7.4), 0.5 mM EDTA, 5 mM KCl, 3 mM MgCl_2_, and a cocktail of protease and phosphatase inhibitors (Roche). A total of 2 mL of the supernatant was applied to 11 mL continuous sucrose gradient (20-55%) in 20 mM Tris (pH 7.4), 0.5 mM EDTA, 5 mM KCl, and 3 mM MgCl_2_. Organelles were separated by ultracentrifugation at 100,000 × g using a Beckman Rotor SW40 Ti for 3 h at 4°C. LDs were isolated by extracting the top 1-mL fraction using a tube slicer (Beckman Coulter), and additional 0.5-mL fractions were collected from top to bottom of the gradient.

### Purification of Mitochondrial Subpopulations

Mitochondria were isolated with slight modifications from a published protocol^37^. Mouse liver was homogenized in Buffer A (20 mM HEPES, 220 mM mannitol, 70 mM sucrose, 1 mM EDTA, pH 7.4) containing protease and phosphatase inhibitors, adjusted to 4 mL, and centrifuged at 600 × g for 10 minutes at 4°C. The supernatant, including the lipid layer, was centrifuged at 12,000 × g for 10 minutes at 4°C (SW41 Ti rotor). For PDM isolation, the lipid-rich phase was removed with a TubeSlicer, diluted in 2 mL Buffer A, and centrifuged at 100,000 × g for 30 minutes (MLS-50 tubes). The lipid layer was discarded, and the pellet was retained as PDM. The residual mitochondrial pellet from the 12,000 × g spin was resuspended in 1.9 mL Buffer A and further purified on a discontinuous Percoll gradient following the manufacturer’s protocol (R&D Systems).

### Sample Preparation for Proteomics

Organelle fractions or tissue lysate were boiled for 5 minutes at 95°C and 1,000 rpm in a 2% SDC buffer (2% sodium deoxycholate and 100 mM Tris-HCl, pH 8.5). The lysates were sonicated using a Diagenode Bioruptor for fifteen 30-second intervals. Protein concentrations were determined using the BCA Protein Assay Kit (Thermo Scientific, 23225). Proteins were then digested overnight at 37°C and 1,000 rpm using a 1:50 protein-to-enzyme ratio of trypsin (Sigma, t6567) and LysC (Wako, 129-02541). The digestion mixture was subsequently reduced and alkylated by adding 10 mM TCEP and 40 mM chloroacetamide and incubated at 40°C in the dark for 10 minutes. Peptides were then acidified with an equal volume of isopropanol and 2% trifluoroacetic acid (TFA), centrifuged at 15,000 × g for 10 minutes, and the supernatants were loaded onto activated triple-layer styrenedivinylbenzene reversed-phase sulfonated Stage Tips (3M Empore). Peptides were washed with 100 µL of 1% TFA in ethyl acetate, 100 µL of 1% TFA in 30% methanol, and 150 µL of 0.2% TFA, and then eluted with 60 µL of elution buffer (80% acetonitrile and 5% ammonia solution). The peptides were lyophilized and reconstituted in 10 µL of MS loading buffer (2% acetonitrile and 0.1% TFA) for mass spectrometry analysis.

### Proteomics Analysis

LC-MS/MS analysis was conducted using 500 ng of peptides on an Orbitrap Exploris 480 equipped with a nano-electrospray ion source and FAIMS (CV50), coupled to an EASY-nLC 1200 HPLC system (all from Thermo Fisher Scientific). The peptides were separated on a 50 cm column with a 75-µm inner diameter, packed with ReproSil-Pur C18-AQ 1.9-µm resin (from Dr. Maisch). This separation occurred at 60°C using a reversed-phase chromatography approach with a binary buffer system of 0.1% formic acid (buffer A) and 80% acetonitrile with 0.1% formic acid (buffer B). The gradient started at 5% buffer B, increased linearly to 45% over 45 minutes, followed by a wash at 95% buffer B, at a constant flow rate of 300 nL/minute. Peptides were ionized by electrospray ionization and introduced into the mass spectrometer. The method employed was a data-independent acquisition (DIA) with a runtime of 1 h. It included one MS1 scan (300 to 1,650 m/z, maximum ion fill time of 45 ms, normalized AGC target of 300%, resolution of 120,000 at 200 m/z), followed by 66 MS2 scans with varying window sizes (fill time of 22 ms, normalized AGC target of 1,000%, normalized HCD collision energy of 30%, resolution of 15,000). Spectra were collected in profile mode under positive ion polarity.

### RNA-Seq Analysis

For RNA-Seq, mRNA was purified from total RNA using poly-T oligo-attached magnetic beads. After fragmentation, first-strand cDNA was synthesized with random hexamers. Second-strand synthesis used dUTP for directional libraries or dTTP for non-directional libraries. Non-directional libraries underwent end repair, A-tailing, adapter ligation, size selection, PCR amplification, and purification. Directional libraries followed the same steps, with an added USER enzyme digestion before amplification. Library quality was assessed using Qubit for concentration, qPCR for quantification, and an Agilent Bioanalyzer for size distribution. Libraries were pooled by effective concentration and sequenced on an Illumina platform (paired-end 150 bp reads) at Novogene.

### Lipidomics

Lipidomic analyses were carried out using the Differential Ion Mobility Shotgun Lipidomics Assay (DMS-SLA)^62^. Sample homogenization, lipid extraction, lipidomics measurements, and lipidomics data processing were performed as extensively described^63,64^. Briefly, 40 μL of mitochondrial and peridroplet mitochondrial fractions isolated from liver (5.0 mg/mL protein) were transferred into 1.5 mL glass vials together with 60 μL of MilliQ water. For accurate quantification, 25 μL of a mix of 77 deuterated internal standards was then added to the samples (Ultimate SplashOne, dFA 18:1, dFA 20:4, dCer d18:0/13:0, Glu Cer(d18:1-d7/15:0), dLacCer d18:1/15:0, 15:0-18:1-d7-PA, and Cardiolipin Mix I (Avanti Polar Lipids, Alabaster, AL, USA)). Lipids were extracted 2x using a modified Matyash extraction protocol with methyl tert-butyl ether (MTBE, LC grade) and methanol (MeOH, MS grade). The dried organic phases were reconstituted in 275 µL of running solvent (10 mM ammonium acetate in dichloromethane: MeOH (50:50, v/v)). For quality control purposes, pool samples of each tissue type were prepared in triplicate as described above. All samples were measured with a SCIEX Exion UHPLC system coupled to a SCIEX QTRAP 6500+ mass spectrometer, equipped with a SelexION differential ion mobility interface (SCIEX, Darmstadt, Germany) and operated with Analyst 1.6.3. The re-dissolved samples were injected using the running solvent at an isocratic flow rate of 8 μL/minute.

### Bioinformatics

#### Statistics and Reproducibility

Sample randomization and blinding were not employed during data collection and analysis. The determination of sample sizes was not based on statistical power analysis; however, the sizes were consistent with those reported in prior studies. For data that did not adhere to a normal distribution, nonparametric methods were applied as detailed in the relevant Methods sections. Statistical analyses were conducted using Microsoft Excel 2016 and Prism software (GraphPad, version 9.5.1). Figures were generated using Adobe Illustrator and BioRender.

#### Proteome Analysis

DIA raw files were processed using Spectronaut software^65^ (version 15.7.220308.50606, Copernicus, developed by Biognosys) utilizing the direct DIA method. The analysis was conducted against the Uniprot human databases: UP000005640_9606 and UP000005640_9606_additional. Standard processing parameters were applied, including trypsin digestion, allowing for peptides ranging from seven to 52 amino acids with up to two missed cleavages. Fixed modification included carbamidomethylation, while variable modifications were methionine oxidation and N-terminal acetylation. Each peptide analysis required a minimum of three and a maximum of six Best N Fragment ions. For quality control, a 1% q-value cutoff for both precursor and protein levels was used, and global median normalization was applied to adjust for MS intensity drifts over time. Quality control was maintained in Spectronaut by excluding contaminants and reverse decoy database hits. Data processing was performed using Perseus software^66^ (version 1.6.15.0) with default parameters except where noted. The assumption of normal distribution was not formally tested. Protein intensities were calculated as the median of replicates, provided there were at least two measurements under the same conditions. For proteome profiling, label-free quantitation (LFQ) values were log2-transformed. Proteins required a minimum of three valid measurements in at least one experimental condition. Missing values were imputed from a normal distribution, downshifted by 1.8, and with a width setting of 0.3. Statistical analysis to identify significantly regulated proteins was carried out using a two-sided Student’s t-test at each timepoint with a permutation-based false discovery rate (FDR) of less than 0.05. Functional annotations for one-sided Fisher’s exact tests were sourced from UniProtKB, Gene Ontology (GO), Kyoto Encyclopedia of Genes and Genomes (KEGG), and CORUM. Results, including complete enrichment analyses, are provided in the Source Data and visualized through representative categories. Unsupervised Euclidean hierarchical clustering was applied to z-scored temporal expression profiles across all cell models and timepoints. Integration of human data from referenced studies was done after averaging and z-scoring data separately for each species, followed by merging.

#### Transcriptome Analysis

Raw FASTQ reads were processed with in-house Perl scripts to remove adapters, poly-N reads, and low-quality reads, generating clean reads for analysis. Quality metrics, including Q20, Q30, and GC content, were calculated, and all subsequent analyses were based on these high-quality reads. The reference genome and annotation files were downloaded, and genome indices were built using HISAT2^67^ (v2.0.5) to align the clean paired-end reads, chosen for its splice-aware mapping that yields improved alignment results. Gene expression levels were quantified with featureCounts^68^ (v1.5.0-p3), and FPKM values were calculated to normalize for sequencing depth and gene length. Differential expression analysis was performed using DESeq2^69^ (v1.20.0) for datasets with biological replicates, applying Benjamini–Hochberg correction with a significance threshold of adjusted P≤0.05.

#### Integration of Proteome and Transcriptome Data

For the integration of the proteome and transcriptome data, Pearson correlation coefficients were computed between the normalized and log2-transformed transcript count data and the log2-transformed label-free quantification (LFQ) values from the proteome. Additionally, Pearson correlation coefficients were calculated for the z-scored temporal profiles of both transcriptome and proteome across various conditions and timepoints. To further analyze these correlations, one-dimensional annotation enrichment was performed on the Pearson correlation coefficients derived from the temporal profiles. Results, including complete enrichment analyses, are detailed in the Source Data and visualized through representative categories.

#### C-COMPASS Analysis

C-COMPASS^20^, a software for PCP data analysis implemented in Python version 3.8.8, was used. Fractionation was imported into C-COMPASS, with samples assigned to conditions, replicates, and fractions. Fractionation datasets were filtered to include proteins identified in at least two replicates per condition, with missing values replaced by zeros and profiles scaled to an area under the curve of one. Median profiles of replicates per condition were rescaled to a 0-1 range for visualization. Neural networks were trained with an organelle marker list derived from experimentally validated marker lists^21,70^. Markers for Underrepresented compartments were up-sampled.

The batch size for up-sampling was set based on the compartment with the most marker proteins, establishing this as the target. Underrepresented marker batches were supplemented with artificial profiles, generated by selecting three random marker profiles, calculating their median, adding random noise (sigma twice the standard deviation of each fraction value), and re-scaling. Profiles for two compartments were created by combining and rescaling random profiles from each compartment. This process was repeated to generate mixed profile batches with 25:75, 50:50, and 75:25 ratios. For each combination and step, the batch size was 5% of the target for single compartments. Each biological replicate from the organelle separation workflow was processed independently through the neural network. The input layer size was determined by the number of fractions in each replicate dataset. This was followed by two hidden dense layers: the second dense layer had a fixed number of neurons equal to the number of classes, while the first dense layer’s size was optimized during hyperparameter tuning. This size ranged between the number of classes plus 40% to 60% of the difference between the input and second dense layer size, with optimization steps of 2. The first dense layer employed a ReLU activation function, whereas the second dense layer utilized a linear activation function. Following these, a ReLU layer was applied to produce only positive values, and a subsequent normalization layer adjusted the values so that they summed to 1 across all neurons. The output of each neuron was then used to calculate the class contribution values. The network optimization was conducted using a random split of the up-sampled data, with 80% for training and 20% for validation. The optimization goal was to minimize the mean squared error. To prevent overfitting, an early stopping callback was employed, monitoring validation loss with a patience of 5 epochs. Hyperparameters, such as the size of the dense layer, the choice of optimizer (Adam, RMSprop, or SGD), and the learning rate (ranging from 10-4 to 10-1 with logarithmic sampling), were tuned using Keras Hyperband. This tuning process was capped at 20 epochs and a factor of 3. The entire optimization procedure, comprising up-sampling, profile mixing, training, and hyperparameter tuning, was executed in three rounds for each replicate dataset, aiming to identify the best neural network architecture. Once identified, the neural network was then trained and applied to the entire dataset, including profiles with unknown localizations. This process was repeated 10 times to generate an ensemble results matrix. Final prediction values were derived by averaging the output values across all rounds, followed by a re-normalization step to ensure that class values summed to 1. CC values were calculated by averaging the neural network raw outputs from the ensemble and filtering them with a threshold covering 95% of the false positive values for each compartment. Values below this threshold were set to 0, and the prediction values across all compartments were re-normalized to sum to 1 per protein. Proteins that retained a single value greater than 1 after filtering were defined as having a single localization. Quality scores, including F1, precision, and recall, were calculated using weighted averaging from scikit-learn. Each prediction was assigned to a distinct compartment based on its main localization, which is defined as the compartment with the highest CC, or (before filtering) with the highest neural network output. Relocalizations were filtered for RLS>1.

#### Organelle Profiling

For clustering and quantification of organelle proteomes, all proteins with an organelle contribution (CC>0) in at least one of the conditions were filtered. The organelle protein list was overlaid with the total proteome across conditions, and proteins with significantly changed levels (permutation-based false discovery rate FDR<0.05) were z-scored, and unsupervised hierarchical clustering was performed. Enrichment analyses were performed against the organelle proteomes as background.

#### Comparison of Mitochondrial Subpopulations

Log₂–transformed LFQ intensities were filtered for proteins with at least three valid values in one condition and annotated as mitochondrial by PCP in at least one condition. Data were median–normalized per sample to account for mitochondrial content. Proteins with ANOVA permutation-based false discovery rate FDR<0.05 were considered significant, and z–scored intensities of these proteins were used for clustering analyses.

#### Lipidomic Data Analysis

Sciex wiff files were converted to mzml using the Proteowizard msconvertGUI tool (v3.0.22074; https://proteowizard.sourceforge.io/download.html). The converted files were subsequently processed using the SLA software (SLA.v1.5; https://github.com/syjgino/SLA/tree/v1.5-keyV4). Lipid species concentrations were corrected for Type-II isotopic overlap using lipid-specific correction factors in ISOcorrectlistV4_1.31 with an extension for cardiolipins (ISOcorrectlistV4_1.3_M1M2M3; https://github.com/Metabolomics-MPC/DMS_based_cardiolipins_analysis) and are reported in nmol/mg protein. Data were processed matrix-wise using R (version 4.3.1) and filtered according to a) missingness (<35% in pool samples, <50% per condition in both conditions in the biological samples), b) coefficient of variation (<25% in pool samples), and dispersion ratio (<50%)^71^. Missing values were imputed using the GSimp imputation approach^72^. For neutral lipid analysis, statistical analysis was performed using with uncorrected two-sided Student’s t-test. For membrane lipid analysis, neutral lipids (triglycerides, diacylglycerols, and cholesteryl esters) were excluded, and the remaining membrane lipids detected in both PDMs and CMs were median-normalized. Statistical analysis was performed using ANOVA with Benjamini–Hochberg FDR correction (q<0.05), and hierarchical clustering was conducted on z-scored values.

## Data Availability

Proteomics datasets generated in this study will be available via the PRIDE partner repository of the ProteomeXchange Consortium. RNA-seq data will be deposited in the Gene Expression Omnibus (GEO).

## Acknowledgements

We thank Robert Farese and all members of the Krahmer and Zeigerer labs for the valuable discussions. We thank Daniel Brandt, Sara Ribicic, Raúl Terrón Expósito, and Daniela Hass for technical assistance, and Ivan Kuzmanov for editorial assistance. These studies were supported by DFG Emmy Noether (KR5166/1 to N.K.), DFG FOR5815 “Lipid Droplet Heterogeneity” (KR5166/2), the European Foundation for the Study of Diabetes (Future Leader Award NNF20SA0066171 to N.K.) and the DFG grant ZE1037/1-3, as well as the Marie Sklodowska-Curie ITN, EU Horizon 2020 (EndoConnect) to A.Z. J.S.B. was supported by a Human Frontier Science Program Fellowship (LT000200/2021-L) and is a Kravis WiSE fellow (Memorial Sloan Kettering Cancer Center). L.F. is a New York Stem Cell Foundation – Robertson investigator. L.F. was additionally supported by the NYSCF and the Memorial Sloan Kettering Cancer Center Support Grant P30CA008748. We also thank the lipidomic and pathology core facilities of HMGU.

## Contributions

N.K. and A.Z. conceived the project and designed experiments. A.M., P.K., and N.K. performed organelle fractionations. A.M. performed proteomic sample preparation. A.M. and D.H. conducted proteomic analyses. M.H. and F.R. conducted lipidomic analysis. N.K., C.P.Y., and D.H. analyzed data. C.P.Y., J.S.B., and L.W.S.F. performed tracing studies. C.P.Y. and Y.K. maintained mouse cohorts and conducted mouse phenotyping. C.P.Y., K.M., S.W., R.S. and Y.K. performed tissue harvesting. C.P.Y., K.M., S.W., and S.Q.G. performed hepatocyte isolations. C.P.Y., K.M., and J.T. performed PFA perfusions. C.P.Y. performed microscopy and cell assays. T.D.M. and S.H. contributed to data discussions. N.K., A.Z., and C.P.Y. wrote the manuscript.

## Extended Data Inventory

**Extended Data Figure 1.**
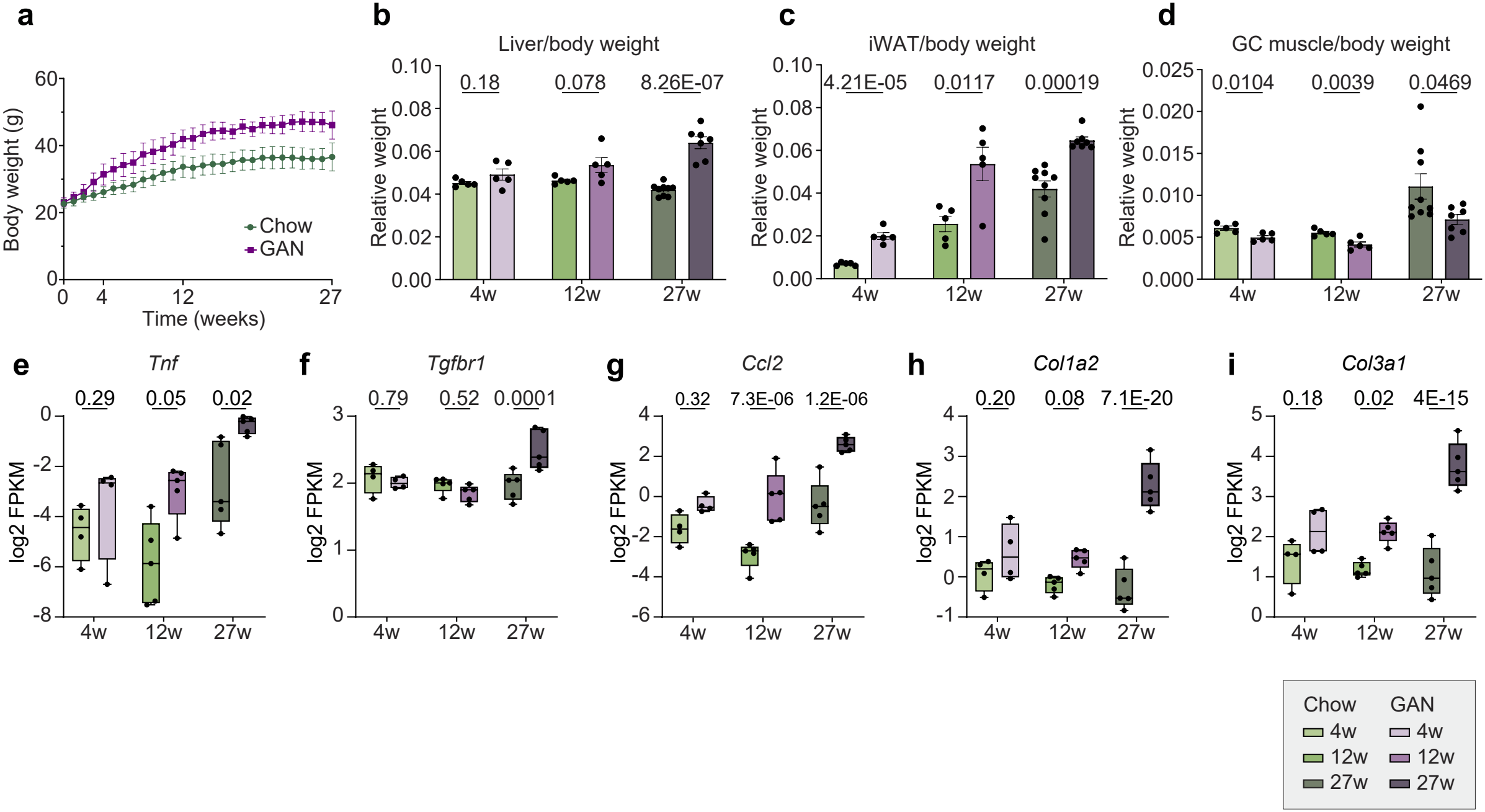
Characterization of mice on a MASLD-inducing diet. (a) Body weights, (b) ratios of liver/body weight, (c) inguinal white adipose tissue (iWAT)/body weight, and (d) gastrocnemius (GC) muscle/body weight (unpaired two-sided Student’s *t*-test, per timepoint; n=5 for 4 and 12 weeks, n=9 for 27w-chow, n=7 for 27w-GAN). Individual data points represent biological replicates. Bars represent means; error bars represent SEM. (e-i) Expression levels of inflammation markers (*Tnf*, *Tgfbr1,* and *Ccl2*) and fibrosis markers (*Col1a2* and *Col3a1*) at the indicated timepoints. FPKM, fragments per kilobase of exon per million mapped fragments. The center line of the boxplot represents the median, the box hinges represent the lower and upper quartiles of the distribution, whiskers extend no further than 1.5 × interquartile range from the hinges, and individual points are shown. Data beyond the end of the whiskers are plotted individually (two-sided DESeq2, individually for each timepoint, padj. <0.05; n=4 for 4 weeks, n=5 for 12 and 27 weeks).

**Extended Data Figure 2.**
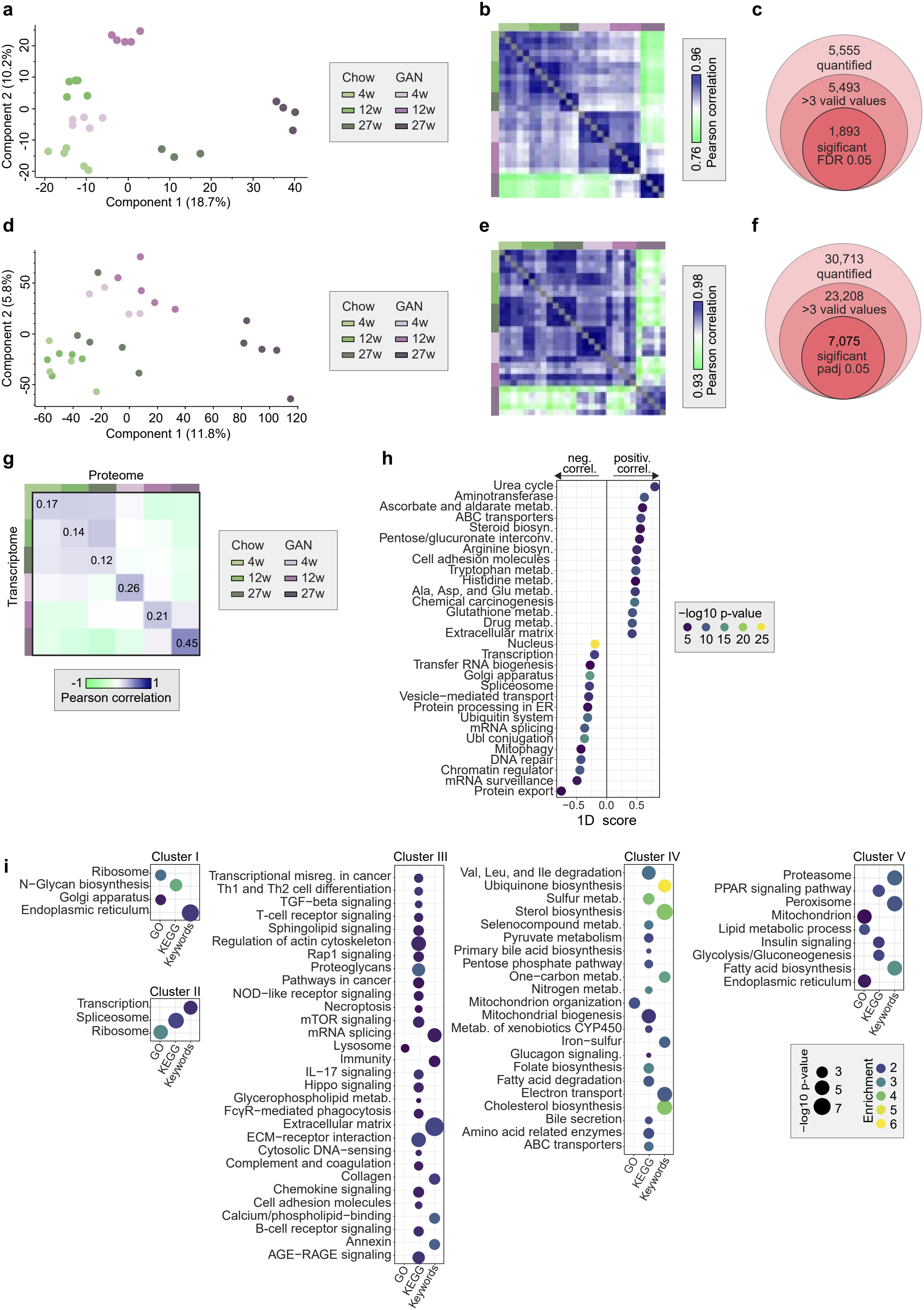
Liver proteomes and transcriptomes of mice on a GAN diet. (a) PCA of liver proteomes. (b) Pearson correlation of liver proteomes. (c) Number of proteins quantified in the proteome, >3 valid values in at least one condition and significantly changed proteins (unpaired two-sided Student’s *t*-test per timepoint, FDR<0.05; n=5 for 4 and 12 weeks, n=3 for 27 weeks). (d) PCA analysis of liver transcriptomes. (e) Pearson correlation of liver transcriptomes. (f) Number of genes quantified in the transcriptome, >3 valid values in at least one condition and significantly changed proteins (two-sided DEseq2, individually for each timepoint, padj<0.05; n=4 for 4 weeks, n=5 for 12 and 27 weeks). (g) Pearson correlation of median values of liver proteomes vs transcriptomes. (h) 1D-annotation enrichment scores on temporal correlation of proteomic and transcriptomic profiles (two-sided 1D annotation enrichment, FDR<0.15). Bubble color reflects the p-value. A complete list of enrichments is provided in Source Data Extended Data Figure 2. (i) Plot of representative enriched GO terms, KEGG pathways, and keywords (one-sided Fisher’s exact test, filtered FDR<0.1) in the indicated clusters of Figure 1n. Bubble size reflects the p-value, and color reflects the enrichment score. A complete list of the enrichments is provided in Source Data Extended Data Figure 2.

**Extended Data Figure 3.**
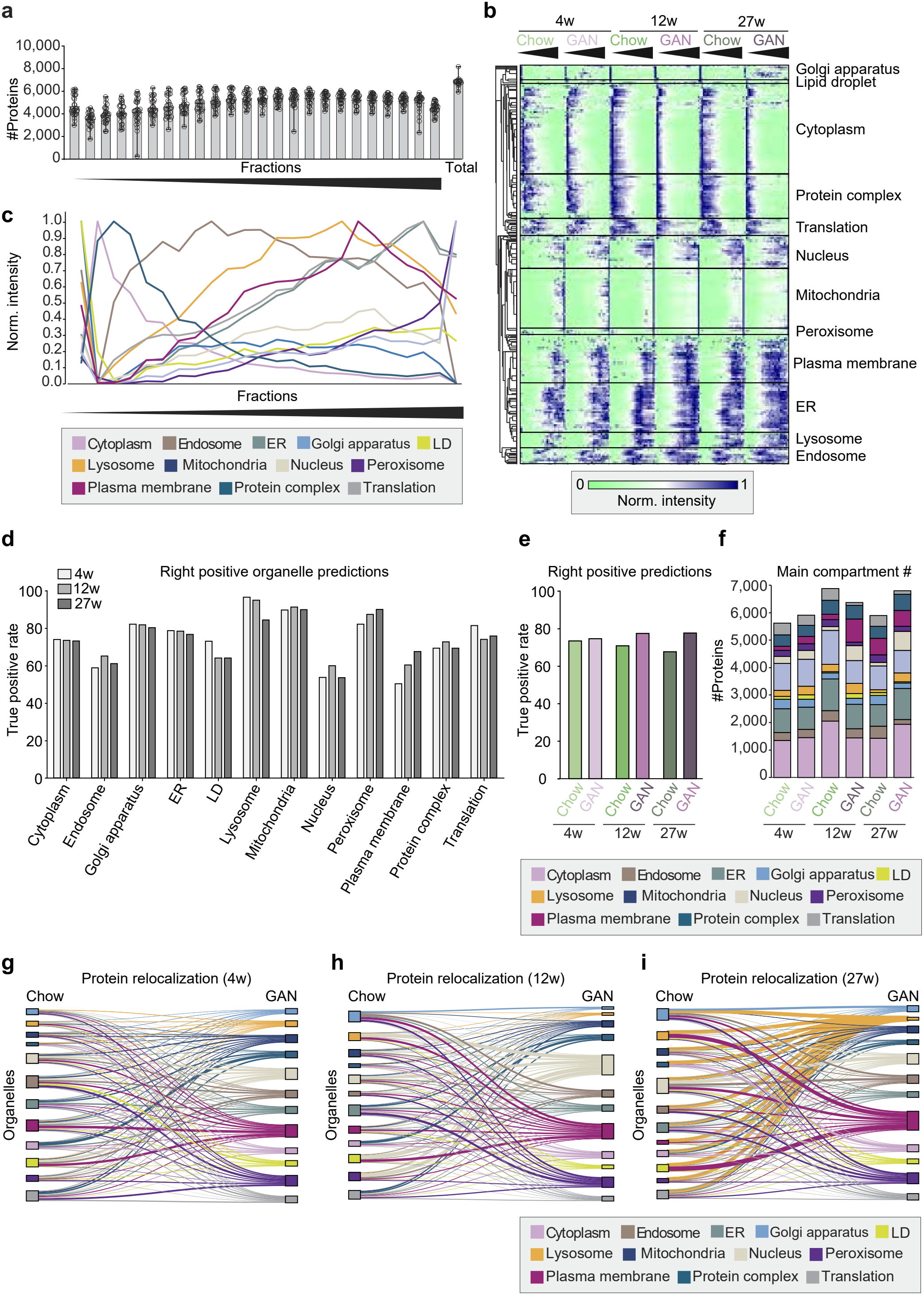
A subcellular organelle map of MASLD progression. (a) Numbers of quantified proteins in organelle fractions (n=36). Bar represents median, individual data points for each fraction for all gradients across all conditions, error bars indicate the full data range (min–max). (b) Unsupervised hierarchical clustering of concatenated median profiles across all six conditions. Enriched GO-CC terms at marked clusters are indicated. (c) Example of median organelle profiles for the 12-week GAN condition. (d) True positive organelle assignments (defined as CC>0 for marker compartment) for organelle marker proteins for all compartments at each organelle map from each timepoint. (e) Weighted average of true positives for each condition. (f) Number of organelle assignments across conditions. (g)-(i) Sankey plots indicating relocalization events for each timepoint. For all proteins RLS>1, the main compartment in the chow diet group (left) is connected to the main compartment in the GAN diet group (right).

**Extended Data Figure 4.**
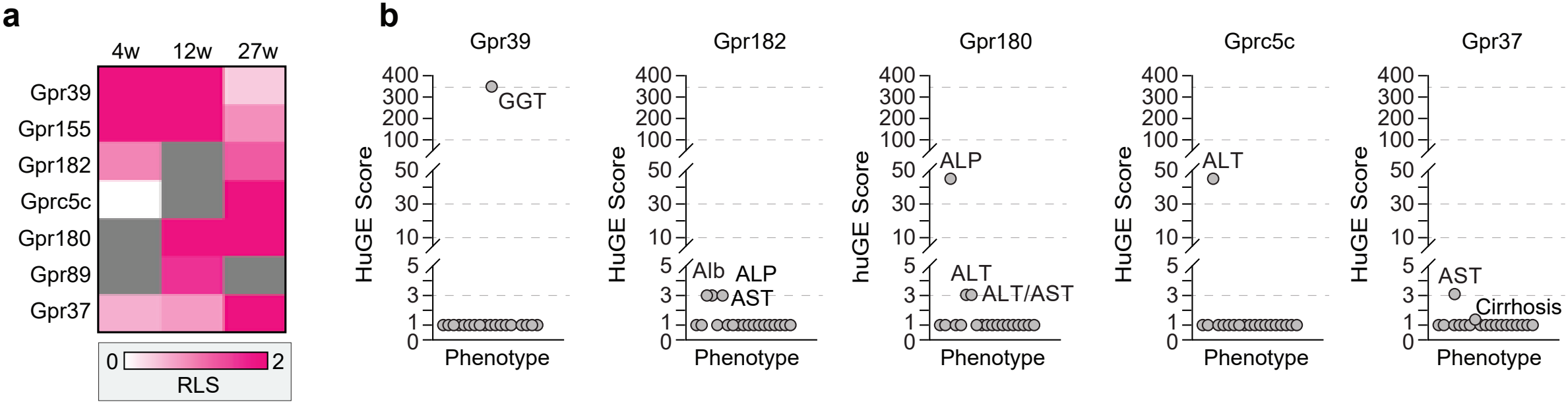
Identification of GPCRs relocalized in MASLD. (a) A heatmap of RLS for GPCRs with RLS>1 for at least one timepoint. (b) Human Genetics Evidence scores (HuGE) of relocalized GPCRs for hepatic traits from T2DKP^26^.

**Extended Data Figure 5.**
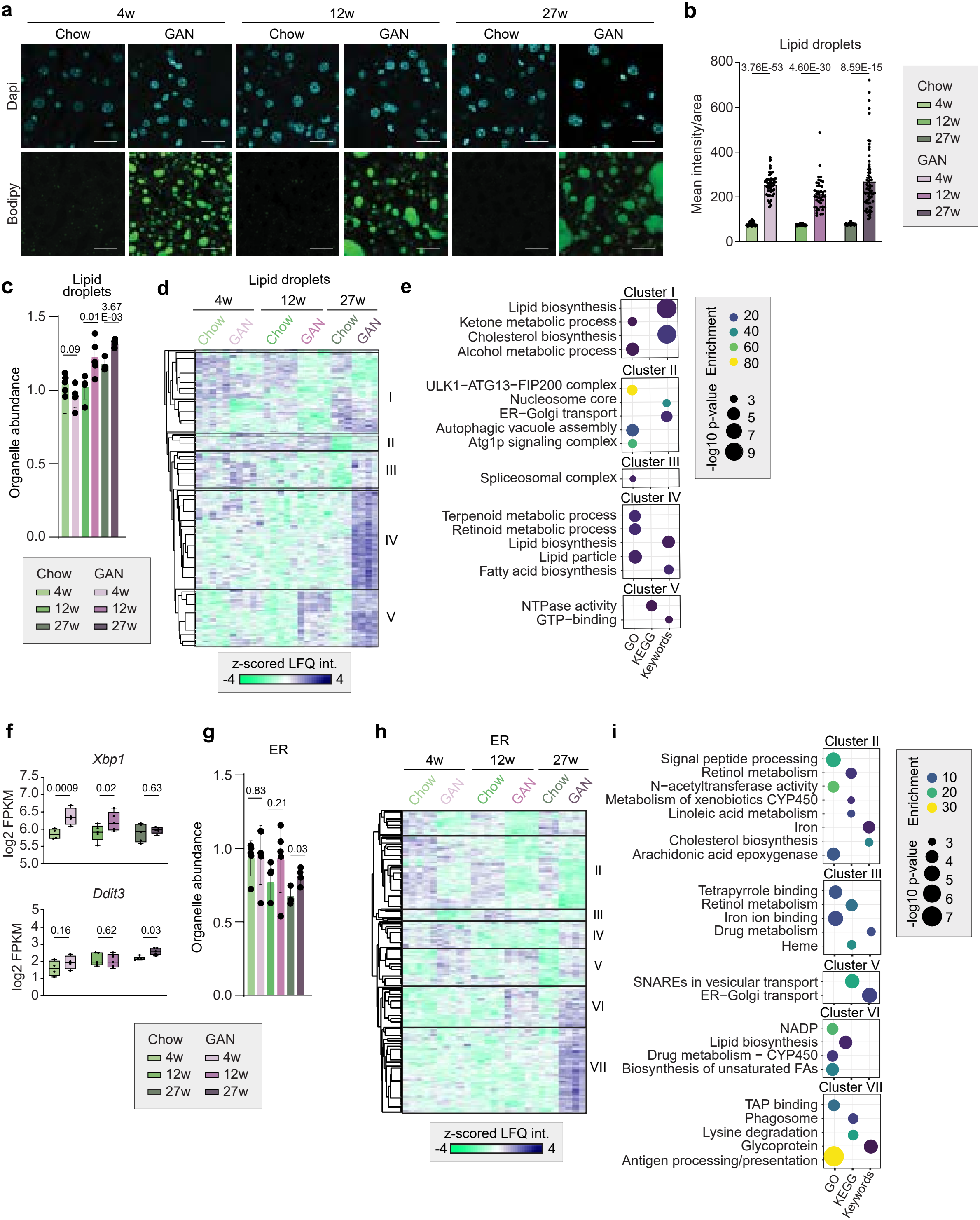
Mapping organelle-specific changes in MASLD. (a) LD staining in liver sections under the indicated conditions using Bodipy. Scale bars, 24 µm. (b) Quantification of LD staining (unpaired two-sided Student’s *t*-test per timepoint; n=3 mice, >40 images analyzed per condition). Individual data points show technical replicates. Bars represent means; error bars represent SEM. (c) Quantification of LD abundance based on summed organelle marker protein intensities, normalized to the chow diet group at 4 weeks. Individual data points show biological replicates. Bars represent medians; error bars represent SD. (d) Unsupervised hierarchical clustering of proteins with LD localization in at least one condition (RLS>1, n=6) and significantly changed in the liver proteome (unpaired two-sided Student’s *t*-test, FDR<0.05; n=5, except n=3 for 27w-chow and n=4 for 27w-GAN). (e) Representative enriched GO terms, KEGG pathways, and keywords for LD-localized proteins (one-sided Fisher’s exact test, FDR<0.15). Bubble size reflects the p-value, and color reflects the enrichment score. A complete list of enrichments is provided in Source Data Extended Data Figure 5. (f) Transcript levels of unfolded protein response (UPR) marker genes. FPKM, fragments per kilobase of exon per million mapped fragments. The center line of the boxplot represents the median, the box hinges represent the lower and upper quartiles of the distribution, whiskers extend no further than 1.5 × interquartile range from the hinges, and individual points are shown. Data beyond the end of the whiskers are plotted individually (two-sided DESeq2, individually for each timepoint, padj. <0.05; n=4 for 4 weeks, n=5 for 12 and 27 weeks). (g) Quantification of ER abundance based on summed organelle marker protein intensities, normalized to the chow diet group at 4 weeks. (h) Unsupervised hierarchical clustering of proteins with ER localization in at least one condition (RLS>1, n=6) and significantly changed in the liver proteome (unpaired two-sided Student’s *t*-test, FDR<0.05; n=5, except n=3 for 27w-chow and n=4 for 27w-GAN). (i) Representative enriched GO terms, KEGG pathways, and keywords for ER-localized proteins (one-sided Fisher’s exact test, FDR<0.15). Bubble size reflects the p-value, and color reflects the enrichment score. A complete list of enrichments is provided in Source Data Extended Data Figure 5.

**Extended Data Figure 6.**
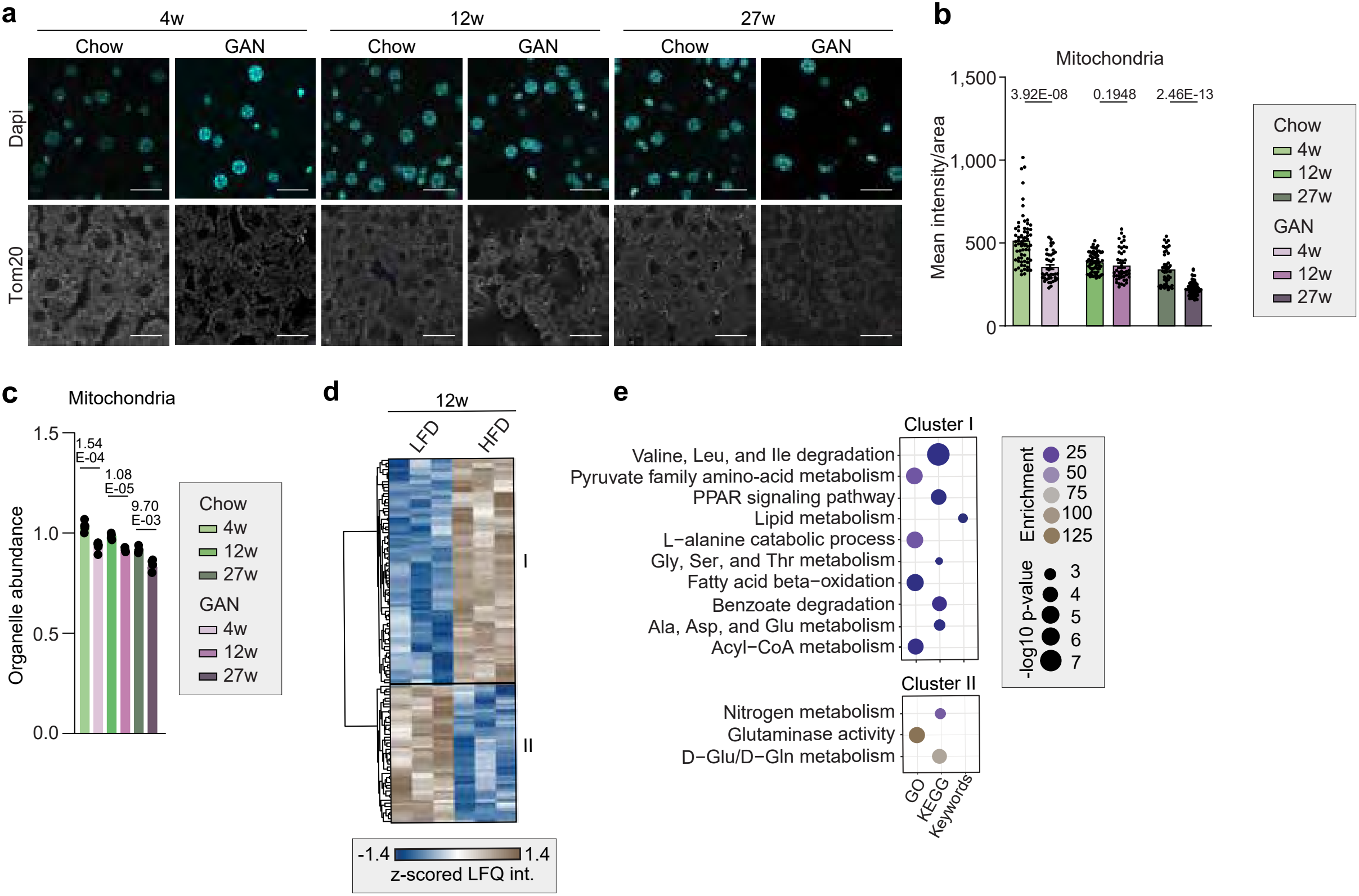
Mitochondrial remodeling in MASLD. (a, b) Immunofluorescence staining and quantification of mitochondria via Tom20 staining in liver sections under the indicated conditions (unpaired two-sided Student’s *t*-test per timepoint; n=3 mice, >40 images analyzed per condition). Scale bars, 24 µm. Individual data points show technical replicates. Bars represent means; error bars represent SEM. (c) Quantification of mitochondria abundance based on summed organelle marker protein intensities. Data are normalized to the chow diet group at 4 weeks. Individual data points show biological replicates. Bars represent medians; error bars represent SD. (d) Unsupervised hierarchical clustering of protein levels of proteins with mitochondrial localization in at least one condition (RLS>1, n=3) and a significant change in liver proteome (unpaired two-sided Student’s *t*-test, FDR<0.05; n=3) in mice fed a traditional high fat diet from published dataset^6^. (e) Plots of representative enriched GO terms, KEGG pathways, and keywords (one-sided Fisher’s exact test, FDR<0.15) relocalized at each timepoint. Bubble size reflects the p-value, and color reflects the enrichment score. A complete list of enrichments is provided in Source Data Extended Data Figure 6.

**Extended Data Figure 7.**
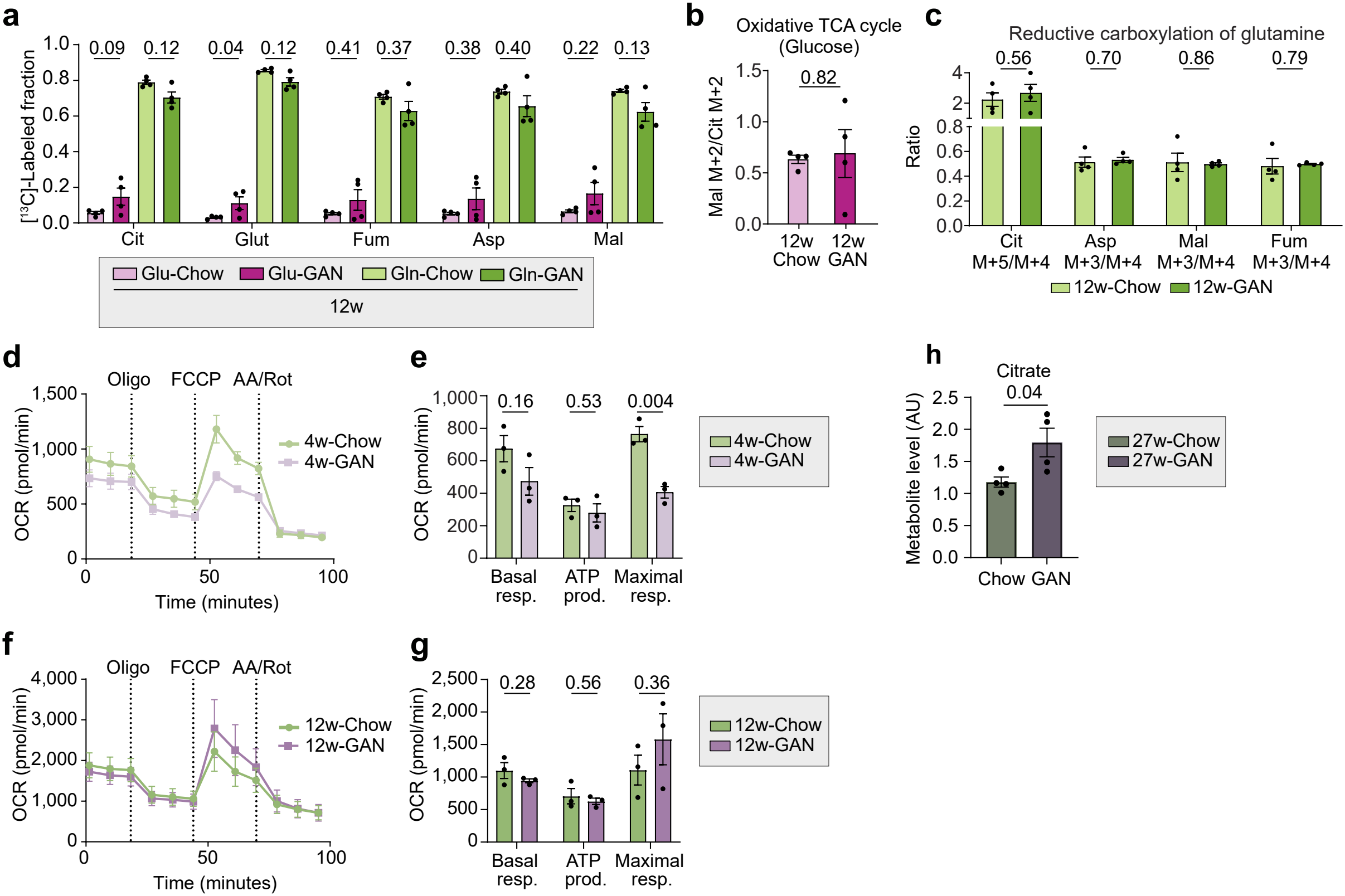
TCA cycle function at 4 and 12 weeks. (a) Total labeling of TCA cycle intermediates from [¹³C]glucose and [¹³C]glutamine in hepatocytes isolated from chow- and GAN-fed mice at 12 weeks (two-way ANOVA with Bonferroni’s multiple comparisons test; n=4 mice). (b) Ratio of m+2 malate to m+2 citrate from [¹³C]glucose from chow- and GAN-fed mice at 12 weeks (unpaired two-sided Student’s *t*-test; n=4 mice). (c) Ratio of the reductive to oxidative carboxylation of glutamine markers from [¹³C]glutamine from chow- and GAN-fed mice at 12 weeks (unpaired two-sided Student’s *t*-test for each comparison; n=4 mice). (d, f) Oxygen consumption rate (OCR) of primary hepatocytes from chow- or GAN-fed mice at 4 and 12 weeks, with quantification of (e, g) basal respiration, ATP production, and maximal respiration (unpaired two-sided Student’s *t*-test; n=3 mice). (h) Total citrate levels in hepatocytes (unpaired two-sided Student’s *t*-test; n=4 mice) from chow- or GAN-fed mice at 27 weeks. Individual data points show biological replicates. Bars represent means; error bars represent SEM.

**Extended Data Figure 8.**
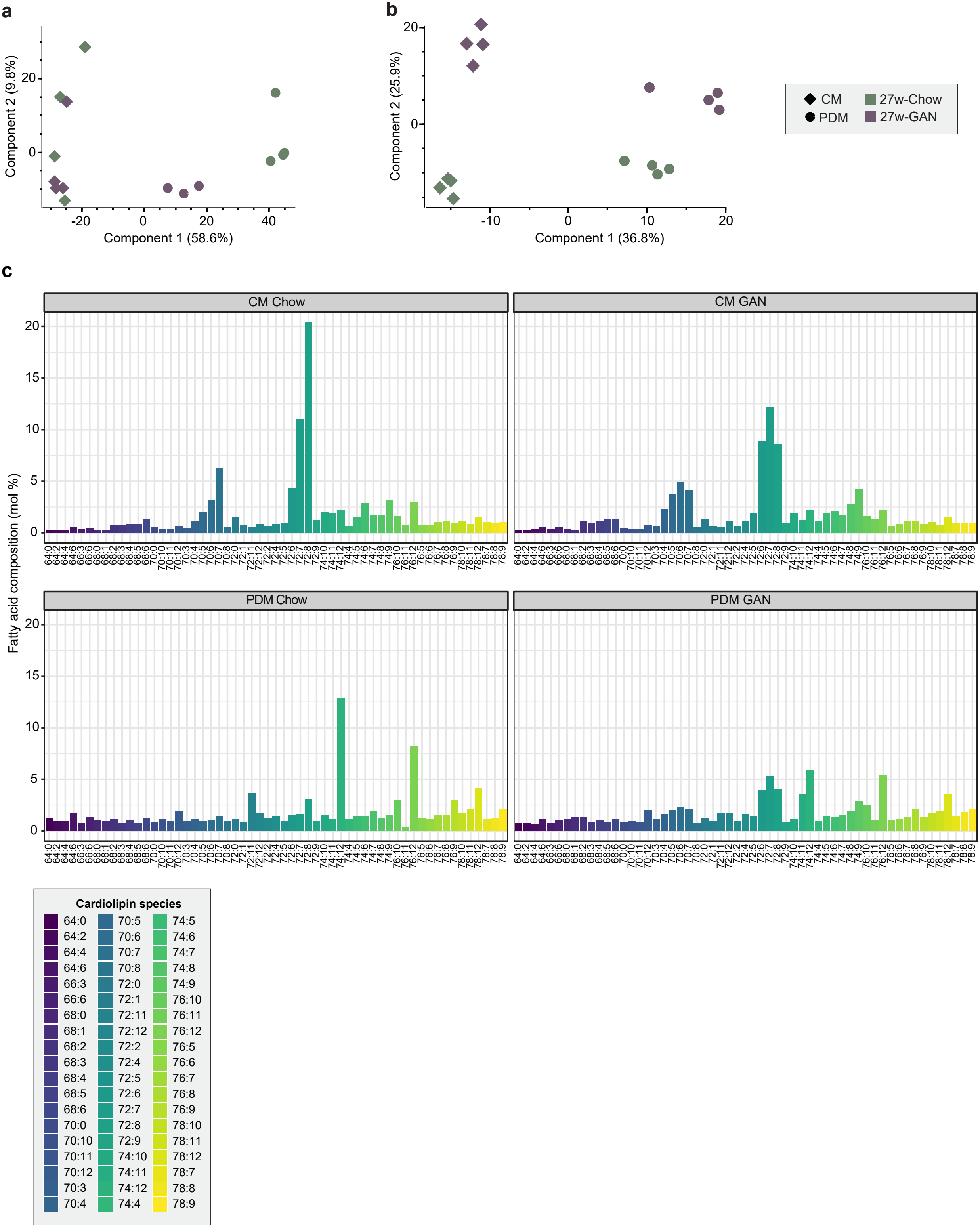
Proteomic and lipidomic analysis of PDMs and CMs at 27 weeks. (a) PCA of CM and PDM proteomes. (b) PCA of CM and PDM lipidomes. (c) Mean fatty acid composition of cardiolipin (CL) species in CMs and PDMs.

**Extended Data Figure 9.**
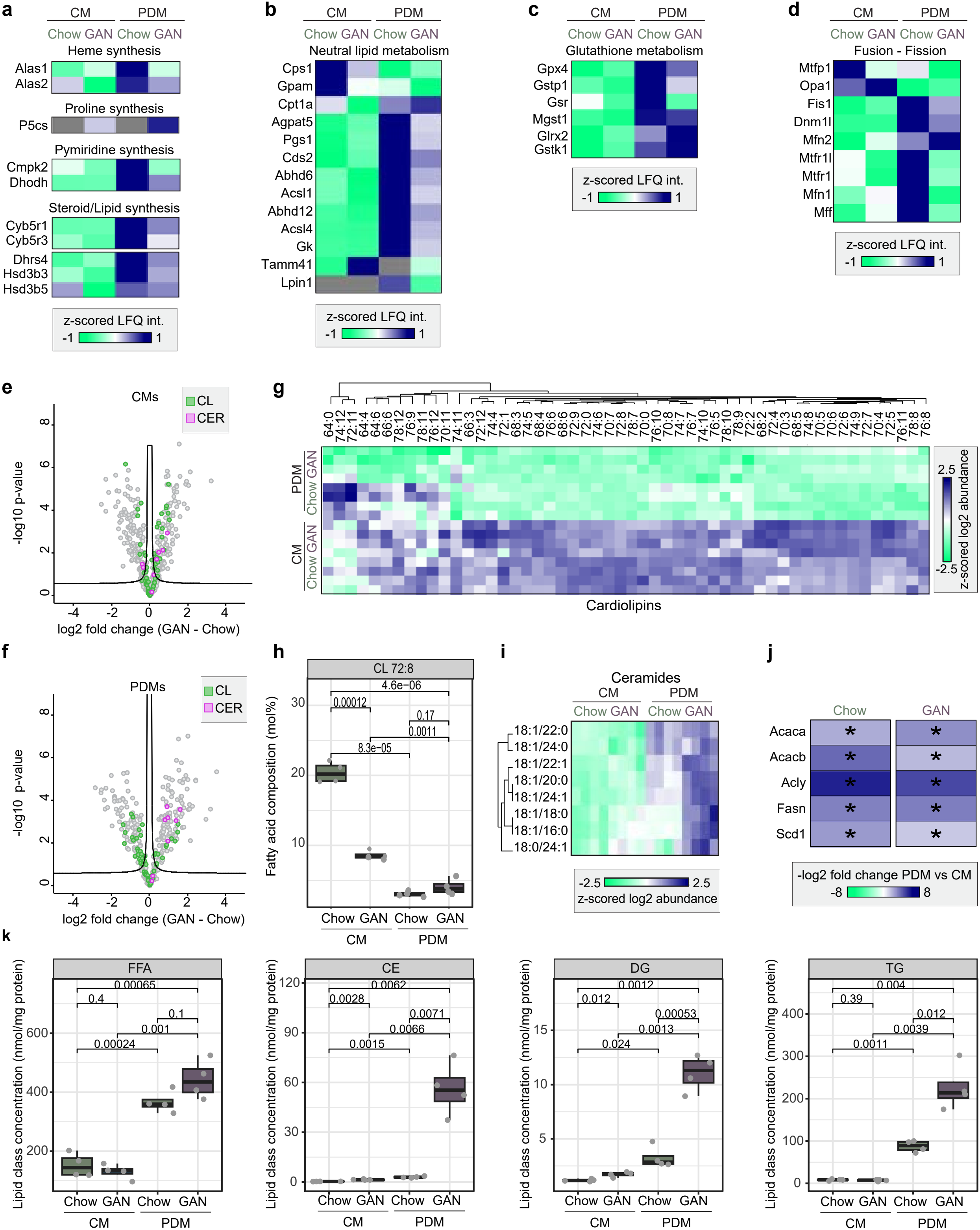
Proteomic and lipidomic remodeling of PDMs and CMs in MASLD. (a-d) Heatmaps of z-scored median LFQ intensities for the indicated proteins and pathways in CM and PDM proteomes at 27 weeks. (e, f) Volcano plots show changes in lipid species concentrations of (e) CMs and (f) PDMs in the GAN versus the chow diet group at 27 weeks. The black line indicates the significance threshold (unpaired Student’s *t*-test, FDR<0.05; n=4). (g) Unsupervised hierarchical clustering of median normalized z-scored lipid species concentrations of significantly changed cardiolipin classes (ANOVA, FDR<0.05; n=4). (h) mol% for CL 72:8 in cardiolipin fatty acid composition across conditions (unpaired two-sided Student’s *t*-test, p<0.05; n=4). Individual data points per mouse are shown. The boxplots represent the median, and the 25th and 75th percentiles; whiskers represent 1.5× the interquartile range. (i) Unsupervised hierarchical clustering of median normalized z-scored lipid species concentrations of significantly changed ceramide species (ANOVA, FDR<0.05; n=4). (j) Fold changes of fatty acid synthesis proteins in PDM versus CM unnormalized fractions before filtering for mitochondrial proteins (unpaired Student’s *t*-test, * indicates FDR<0.05; n=4, except GAN=3). (k) Concentrations of indicated lipid classes in the mitochondrial subpopulations in the GAN versus chow diet group at 27 weeks (unpaired two-sided Student’s *t*-test, p<0.05; n=4). Individual data points per mouse are shown. The boxplots represent the median, and the 25th and 75th percentiles; whiskers represent 1.5× the interquartile range.

Supplementary Table 1

Supplementary Table 2

Supplementary Table 3

